# Recurrence as a signal axis enables variant detection from low-pass single-cell genome sequencing

**DOI:** 10.64898/2026.12.22.776192

**Authors:** Jay A.A. West, Bret Wallace, Kyle Hukari, Yves Moné, Azad Ahmed, Garth D. Ehrlich, Shaun Lonergan

**Affiliations:** Aclarity Genomics, Morrisville, NC, USA; Aclarity SRL, Constanta, RO; Department of Microbiology and Immunology, Center for Genomic Sciences, Drexel University College of Medicine, Philadelphia, PA, USA; Institute for Molecular Medicine and Infectious Disease, Drexel University College of Medicine, Philadelphia, PA, USA

## Abstract

Single-cell DNA sequencing can resolve tumor heterogeneity and clonal structure, but nucleotide-level analyses generally require substantial sequencing depth, limiting the number of cells that can be examined. Here, we introduce REVEAL (Recurrence-based Variant Evaluation Across Large populations), a framework for extracting high-quality genomic sequence data from ultra-low-pass single-cell DNA sequencing by leveraging recurrence across independently sampled cells. Rather than requiring comprehensive reconstruction of each cellular genome, REVEAL treats each cell as an independent measurement: stochastic sequencing and amplification errors become rapidly improbable with increasing cellular recurrence, whereas reproducible genomic sequence features persist. Systematic signals arising from sequence homology and alignment ambiguity are distinguished through orthogonal sequence-placement and genomic-context analysis. Applying REVEAL to independently generated data from 9,094 cells across eight primary breast tumors, sequenced predominantly with 36–50-bp single-end reads at approximately one million reads per cell, we recover and integrate copy-number variation, recurrence-supported SNVs and INDELs, focal amplification architecture, and mitochondrial lineage markers. Ambiguity-aware analyses distinguish recurrent mapping artifacts from biological structure and reveal an extreme ∼899-kb focal MYC amplicon in TN8 with a mean copy number of 43.8 and recurrent breakpoint architecture. At a deliberately selected clustering resolution of 15 CNV-derived groups per tumor (120 analysis groups across eight tumors), integration of genomic layers demonstrates that nuclear and mitochondrial sequence variation provides additional resolution within CNV-defined populations. These results establish cellular recurrence as an orthogonal signal axis for low-pass single-cell genome analysis. REVEAL shifts genomic inference from comprehensive reconstruction of individual cells toward population-scale genomic reconstruction, providing a scalable framework for mapping tumor heterogeneity from sparse single-cell genomes.

## Introduction

Single-cell sequencing has fundamentally transformed our understanding of cellular heterogeneity[1–4], but the recognition that phenotypically similar cells can exhibit markedly different biological responses predates modern genomic technologies. Early studies demonstrated substantial cell-to-cell variability in cellular state, stochastic gene expression, and responses to external stimuli [5–7]. In pulmonary toxicology, for example, phenotypically related Clara cells exhibited markedly different susceptibility to xenobiotic injury as a function of metabolic and detoxification capacity, including differences in cytochrome P450 activity and intracellular glutathione [8–12]. Subsequent single-cell transcriptomic studies further demonstrated that heterogeneous cellular populations can generate distinct and biologically consequential responses that are obscured by population-averaged measurements [13, 14].

Cellular heterogeneity is particularly important in cancer. Nowell’s clonal evolution model proposed that tumors arise through progressive genetic diversification and selection among evolving cellular populations[15]. Subsequent cancer-genome sequencing established extensive genetic heterogeneity and subclonal variation within tumors [16, 17], while single-cell genomic studies made it possible to observe this structure directly[18]. Pioneering work by Navin and colleagues used single-cell copy-number variation (CNV) to reconstruct clonal architecture and tumor evolution in breast cancer [19, 20]. These studies established the power of single-cell genome analyses but also exposed a fundamental tradeoff: copy-number structure can be recovered from relatively sparse genome sampling, whereas nucleotide-level variant detection generally requires substantially greater per-cell sequencing depth.

The ability to interrogate individual genomes has itself depended on major advances in genome amplification and sequencing. Multiple-displacement amplification using Φ29 DNA polymerase enabled broadly representative whole-genome amplification from extremely limited starting material [21, 22], and subsequent methods improved amplification uniformity, fidelity, and recovery of single-nucleotide and structural variation from individual cells[23–25]. Molecular consensus and related error-suppression approaches have further increased the accuracy achievable from individual genomes [26]. Collectively, these technologies have progressively improved the completeness and accuracy with which an individual cellular genome can be reconstructed, but high-resolution single-cell genome analysis remains coupled to substantial sequencing requirements and therefore to the number of cells that can practically be examined.

A different scaling principle emerged in single-cell transcriptomics. The development of scalable microfluidic and compartmentalized methods enabled hundreds to thousands and ultimately tens of thousands of cells to be measured in parallel [4, 27, 28]. Importantly, low-coverage single-cell RNA sequencing demonstrated that biologically meaningful cellular heterogeneity could be recovered despite sparse measurements within each individual cell. Pollen, Nowakowski and colleagues showed that relatively shallow single-cell transcriptomes retained sufficient information to distinguish cellular populations and biological states [4], and subsequent high-throughput approaches extended this principle to increasingly large cellular populations [28, 29]. These studies demonstrated that completeness of each individual cellular measurement is not necessarily required to reconstruct the organization of a population.

Single-cell DNA sequencing has not fully undergone an analogous transition. The approximately 3.1-Gb human genome creates a substantially larger sampling problem than the expressed transcriptome, while whole-genome amplification introduces allele dropout, amplification bias, and nucleotide errors that complicate interpretation of sparse sequence observations. Consequently, low-pass single-cell DNA sequencing has been used extensively for CNV analysis, whereas genome-wide detection of single-nucleotide variants (SNVs) and small insertions and deletions (INDELs) has generally required substantially greater per-cell sequencing depth. Most approaches have therefore sought to improve the information recovered from each individual cell through greater sequencing depth, improved amplification chemistry [22–25], or molecular error-suppression strategies [26].

Previous studies established that increasing cellular sampling can partially compensate for reduced sequencing depth. Zhang and colleagues showed that amplification and allelic bias can be substantially independent across single-cell genomes and that, at a fixed sequencing effort, distributing reads across many independently amplified cells improved population-level allelic and variant recovery relative to deeply sequencing fewer cells [30]. Their census-based strategy further demonstrated that requiring variants to recur across independent libraries suppressed stochastic amplification and sequencing errors. Alves and Posada subsequently examined this depth–cell-number relationship systematically, demonstrating that increasing cell number could preserve substantial variant and clonal information at reduced per-cell depth, while also exposing the principal limitation of this scaling strategy: increasing sparsity of individual-cell genotype matrices ultimately compromised fine clonal and phylogenetic reconstruction [31].

These studies suggest that reduced per-cell depth does not necessarily eliminate genomic information from a population, but increasingly leaves that information sparsely distributed across independently sampled cells. We extend this principle into the ultra-low-pass regime by using progressive cellular recurrence as an analytical signal axis. Amplification and sequencing errors arising independently in different cells are unlikely to generate the same exact alternate allele at the same genomic coordinate repeatedly, whereas inherited and clonally propagated genomic features can recur across related cells. For a prespecified set of cells, if an exact erroneous allele occurs independently in each cell with probability *p*, observing the same error independently in *k* specified cells has probability *p^k*. This fixed-cell illustration does not account for the number of possible *k*-cell subsets in a larger cohort. For *n* evaluated cells, the probability of recurrence in at least *k* cells is instead the upper tail of a binomial distribution; this population-level model was used for quantitative analyses. Cellular recurrence therefore provides an orthogonal axis for progressively distinguishing stochastic observations from reproducible genomic signal.

This principle does not imply that recurrence alone establishes biological authenticity. Sequence homology, repetitive genomic regions, alignment ambiguity, and other systematic processes can generate reproducible signals across cells and therefore violate the assumption of independent error. Recurrence instead provides a first distinction between stochastic and reproducible observations; orthogonal information regarding sequence placement, genomic context, depth, and structural variation is subsequently required to distinguish reproducible technical signals from biological variation. This distinction is particularly important under ultra-low-pass conditions, where each cell contributes sequence information to only a small fraction of genomic loci.

## Results

Here, we introduce REVEAL (Recurrence-based Variant Evaluation Across Large populations), a framework designed to extend population-level genomic inference into the ultra-low-pass single-cell sequencing regime. Rather than requiring comprehensive reconstruction or independent genotyping of each cellular genome, REVEAL integrates sparse observations across large cellular populations while preserving cell identity. To distinguish analytical performance from the performance of a particular amplification chemistry, we then evaluate the framework using independently generated publicly available single-cell sequencing data from Navin and colleagues [19, 20]. These data were generated without optimization for REVEAL and consist predominantly of short, single-end sequencing at approximately one million reads per cell, providing a stringent test of the analytical framework independent of the chemistry in which it was developed.

Across 9,094 evaluable cells from eight primary breast tumors, we show that recurrence progressively reduces stochastic SNV and INDEL candidate space while exposing systematic sequence-placement artifacts that require orthogonal ambiguity-aware filtering. Integration with independently reconstructed CNV profiles summarizes tumor-specific genomic features and distinguishes broad, regional, and focal amplification architectures, including an extreme approximately 899-kb MYC-containing amplicon in TN8. NUMT-aware analyses further recover mitochondrial sequence information and identifies locus-resolved mitochondrial variants associated with independently defined nuclear genomic groups. Finally, integration of CNV, recurrent nuclear sequence variation, and mitochondrial markers produces a multidimensional genomic atlas evaluated at a chosen resolution of 15 groups per tumor (120 analysis groups total). The results establish cellular recurrence as an additional signal axis for extracting and integrating genomic information from sparse single-cell sequencing and provide a framework for reconstructing tumor genomic structure across large populations of individual cells.

### 1. Recurrence across cells provides an orthogonal axis for suppressing stochastic error

Low-pass single-cell sequencing produces sparse genomic observations within each cell, such that candidate single-nucleotide variants (SNVs) are dominated by errors introduced during amplification, sequencing, and alignment. We hypothesized that recurrence across independently processed cells could provide an additional axis for distinguishing stochastic errors from reproducible genomic signals. Amplification and sequencing errors should generally arise independently among cells, whereas germline polymorphisms and somatic variants propagated through shared cellular lineages can recur at the same genomic position.

This distinction is illustrated in Figure 1A–C. Although individual cells contain numerous candidate errors, independently arising sequencing errors are unlikely to produce the same alternate allele at the same genomic coordinate in multiple cells. If the per-cell probability of a particular erroneous allele is 10⁻³, the probability of that error in at least three distinct independent cells is p³=10⁻⁹. This fixed-cell calculation is illustrative only: it is not the probability that the error occurs in any three cells among a cohort of approximately 1,000. For n evaluated cells, the cohort-wide probability of support in at least k cells is P(X≥k) for X distributed as Binomial(n,p), and this binomial upper-tail model was used for the quantitative error estimates. Systematic signals caused by sequence homology, alignment ambiguity, or reproducible assay behavior need not follow the independence assumption.

**Figure 1.**
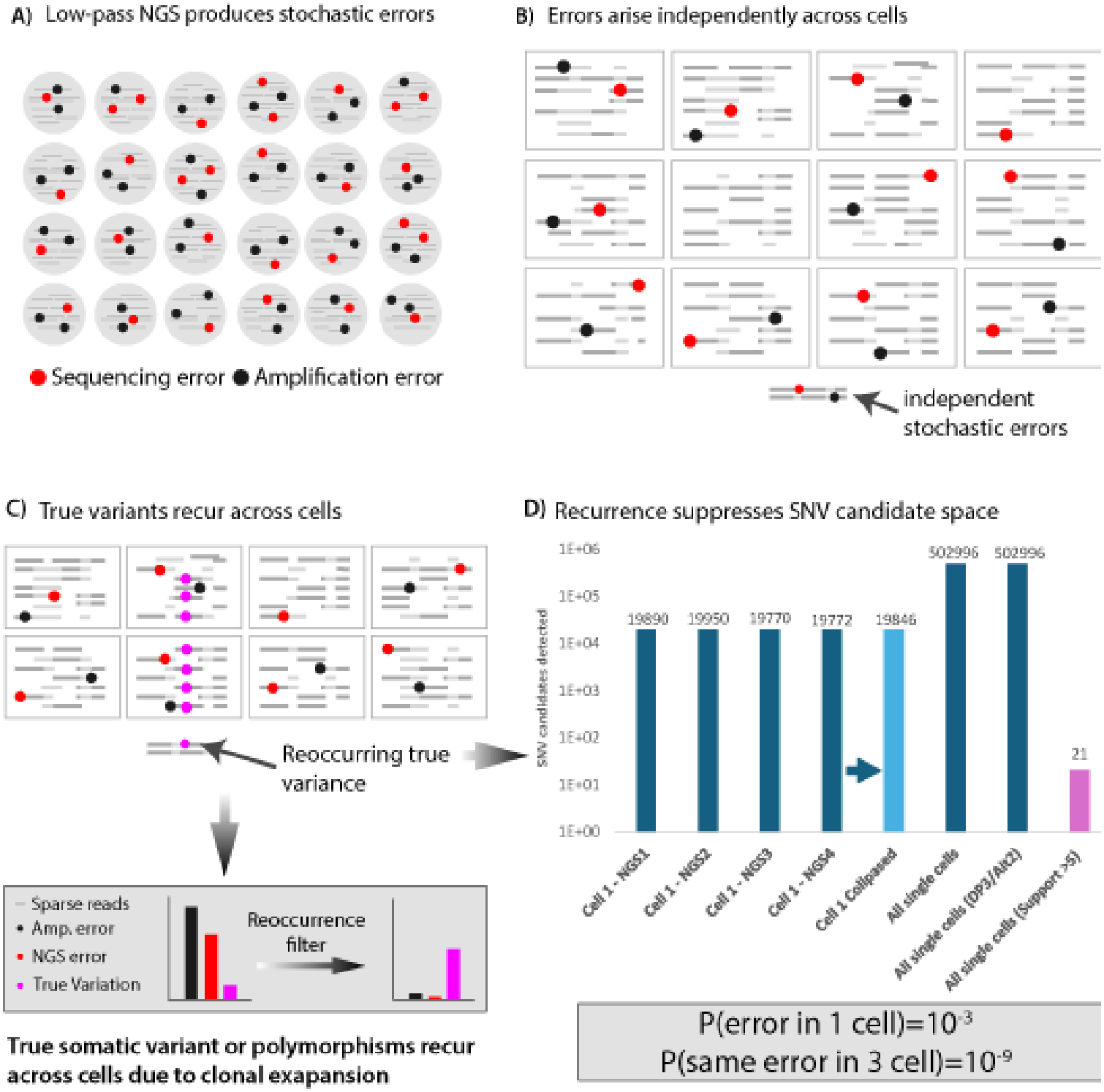
Recurrence across independent single cells suppresses stochastic SNV noise: **(A)** Low-pass single-cell sequencing produces sparse candidate SNVs dominated by stochastic error arising from amplification and sequencing processes. (B) Errors at a given genomic position arise independently across cells, resulting in uncorrelated noise profiles in individual single-cell datasets. (C) In contrast, biologically propagated genomic variants recur across cells due to shared lineage relationships. A recurrence-based filter enriches for shared biological signal while suppressing stochastic error. (D) Empirical demonstration of recurrence-based error suppression. Individual cells yield ∼2×10⁴ candidate SNVs, while collapsing reads across cells expands the raw candidate space (∼5×10⁵ sites). Conventional read-support filtering (DP3+ALT2) reduces this space only modestly. In contrast, requiring recurrence across cells (>5 cells) reduces the candidate set by orders of magnitude, yielding a small set of high-confidence recurrent loci. This behavior is consistent with suppression of independent stochastic error across cells. The p^k^ fixed-cell illustration applies only to prespecified cells; cohort-wide expectations were calculated with the binomial upper-tail model.

We therefore developed REVEAL (Recurrence-based Variant Evaluation Across Large populations), a framework in which candidate alleles are evaluated according to the number of cells providing support for the same alternate allele at the same genomic position. Increasing recurrence requirements—for example, support in ≥3, ≥5, or ≥10 cells— should progressively suppress independently arising errors while retaining signals shared through germline inheritance, clonal ancestry, or other reproducible biological processes.

We first evaluated this principle in a proof-of-concept multicell dataset (Fig. 1D). Individual cells contained approximately 19,800 candidate sites, consistent with a large stochastic background under sparse sequencing. Combining reads across cells without requiring cellular recurrence expanded the candidate space to approximately 5.0 × 10⁵ sites. Conventional depth and alternate-read requirements reduced this space only modestly because they evaluated aggregate read support without determining whether supporting observations originated from different cells.

In contrast, requiring the same candidate allele to recur across cells reduced the candidate space by several orders of magnitude, yielding 21 loci at the stringent recurrence threshold shown in Figure 1D. This contraction is consistent with the expected suppression of independent amplification and sequencing errors. Recurrence, however, establishes reproducibility rather than biological authenticity: germline variants, clonally propagated somatic variants, and systematic mapping artifacts can all recur across cells. Recurrence therefore provides a powerful first-stage error-suppression strategy, but sequence context, allele identity, and mapping behavior remain necessary for distinguishing biological variants from reproducible technical artifacts.

### 2. Recurrence suppresses stochastic noise but reveals structured genomic artifacts

We next evaluated recurrence-based candidate detection in 986 single cells from the MB157 dataset. Following read merging and alignment, the dataset contained 980,520,649 mapped reads, with a mean of 994,440 reads per cell with a mapping rate of 99.62% (Fig. 2A). At 50 bp per mapped read, this corresponds to 15.8× nominal aggregate haploid coverage (mapped bases divided by 3.1 Gb). Mean nominal coverage per cell was 0.016× (15.8× divided by 986 cells). These arithmetic coverage estimates are distinct from empirical breadth after alignment and filtering. Variant discovery from the collapsed BAM using minimum depth and alternate-read requirements of DP≥3 and ALT≥2 identified 2,926,505 candidate loci.

**Figure 2.**
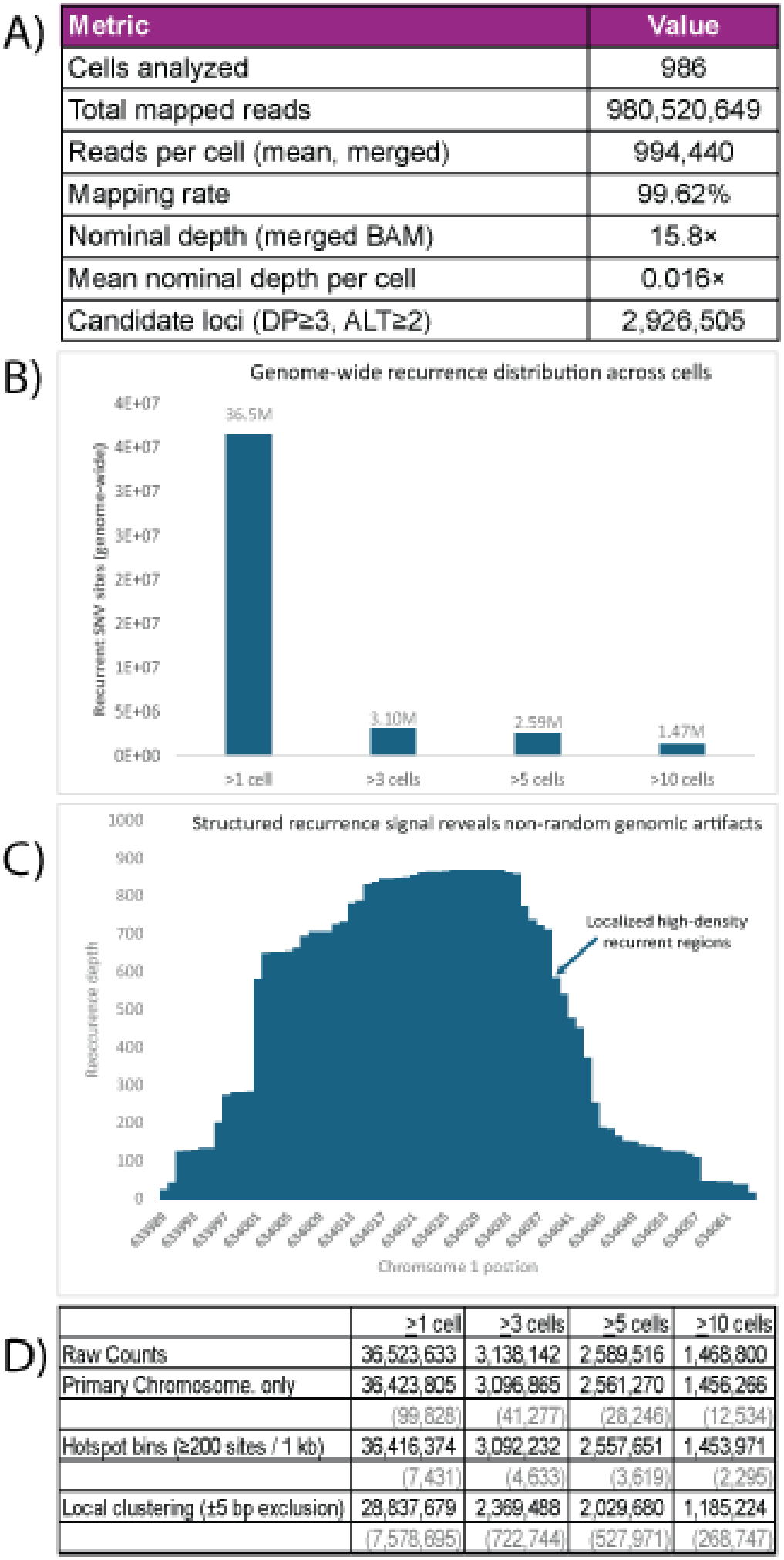
Recurrence-based filtering reveals mapping-driven artifacts and defines a high-confidence SNV space: (A) MB157 dataset summary (986 cells; ∼980M reads; 99.62% mapped), yielding ∼16× merged genome coverage (∼0.016× per cell) and ∼2.9M candidate loci (DP≥3, ALT≥2). (B) Recurrent SNV sites decrease from 36.5M (≥1 cell) to 3.14M (≥3), 2.59M (≥5), and 1.47M (≥10), reflecting suppression of stochastic noise. (C) Example of mapping artifact at chr1:633,989– 634,072 (depth >850×), overlapping a NUMT region homologous to chrM. Misalignment of abundant mitochondrial reads produces highly recurrent, non-biological signal. (D) Stepwise filtering shows minimal impact from primary chromosome and hotspot removal, but substantial reduction from excluding locally clustered variants (±5 bp), identifying local clustering as the dominant artifact class. ∼1.19M sites (≥10 cells) remain after filtering.

We first evaluated the genome-wide distribution and coverage characteristics of the aggregated data (Supplementary Fig. S1A–F). Total mapped reads varied among chromosomes largely in proportion to chromosome length (Supplementary Fig. S1A). After normalization by chromosome size, read densities were broadly comparable, although chromosome-specific variation remained, as expected from differences in sequence composition, mappability, and copy-number state (Supplementary Fig. S1B). Across chromosome 1, empirical depth in 1-Mb bins was generally approximately 12–16× outside the centromeric dropout and the narrow repeat-associated peak (Supplementary Fig. S1C). This empirical, chromosome-specific profile is consistent with, but is not the same quantity as, the 15.8× nominal genome-wide aggregate estimate. These results indicate broad genome representation with minor locus- and chromosome-specific coverage variation.

Chromosome 1 coverage breadth remained high as the required depth threshold increased: 92.37% of bases were covered at ≥1×, 92.15% at ≥2×, 90.05% at ≥5×, and 73.62% at ≥10× in the aggregated dataset (Supplementary Fig. S1D).

These chromosome-specific empirical values are reported separately from nominal genome-wide depth. Thus, although individual cells sparsely sampled the genome, aggregation across cells produced extensive representation suitable for recurrence analysis.

Approximately 71% of the reads were categorized as unique-cell observations, whereas 29% represented repeated observations at the same loci (Supplementary Fig. S1E). This distribution is consistent with most of the recurrence signal being contributed by separately assigned cellular observations rather than repeated sampling alone. However, because these libraries were not indexed with unique molecular identifiers, these proportions do not by themselves prove that every contributing read originated from a distinct template molecule.

Regional inspection further demonstrated that broad genomic coverage can coexist with sharply localized technical irregularities. Along chromosome 1, depth generally remained near the aggregate baseline but included a narrow high-depth peak adjacent to a low- or zero-coverage interval (Supplementary Fig. S1F). This pattern is more consistent with regional differences in sequence complexity, reference representation, or mappability than with a chromosome-wide sequencing imbalance. It also illustrates why genome-wide coverage summaries alone cannot exclude localized alignment artifacts.

As an orthogonal assessment of allele specificity, we examined recurrence-supported observations at representative canonical variant loci (Supplementary Fig. S1G). At PIK3CA E542, PIK3CA E545, PIK3CA H1047, KRAS G12, BRAF V600, and NRAS Q61, the observed alternate base matched the expected allele across the supporting libraries. These loci were supported by 10–21 reads distributed across 10–18 sequencing runs, with no discordant alternate allele recorded in the mixed-SRR category. Recovery of the expected base—not merely recurrent non-reference signal—demonstrates that recurrence can retain allele-specific information at established variant positions. These examples provide positive support for the framework but do not imply that every recurrence-supported locus is biologically valid.

We then constructed a permissive union of cell-level candidate calls and quantified the number of genomic sites supported across increasing numbers of cells. This union is analytically distinct from the 2,926,505 collapsed-BAM candidates reported in Figure 2A because it begins with permissive calls made within individual cells. The union contained 36,523,633 sites observed in at least one cell, 3,138,146 observed in ≥3 cells, 2,589,516 observed in ≥5 cells, and 1,468,800 observed in ≥10 cells (Fig. 2B). The approximately 90% reduction between the ≥1-cell and ≥3-cell sets demonstrates that even a modest recurrence requirement removes most of the stochastic candidate space.

The residual recurrence-supported signal was not uniformly distributed across the genome. Instead, recurrent sites formed sharply localized high-density regions (Fig. 2C), indicating that some technical signals were reproducibly generated across cells and therefore violated the independent-error model. A representative interval at chr1:633,989–634,072 reached a recurrence depth exceeding approximately 850 cells despite the low per-cell coverage. The interval overlaps a nuclear mitochondrial DNA segment with homology to chrM:3,913–9,755. Reads derived from abundant mitochondrial DNA can therefore align to the homologous nuclear sequence, producing a narrow high-depth signal across many cells. This example demonstrates that recurrence efficiently suppresses independent errors but cannot eliminate systematic errors generated by sequence homology.

We next quantified the effects of several orthogonal filters on the recurrence-supported candidate space (Fig. 2D). Restriction to primary chromosomes produced only small changes across recurrence thresholds, indicating that non-primary contigs were not the principal source of residual signal. Exclusion of hotspot bins containing ≥200 candidate positions per kilobase also produced relatively modest reductions, particularly at higher recurrence thresholds. Broad interval-level filtering alone therefore did not account for most remaining candidates.

The greatest reduction resulted from excluding locally clustered candidate positions, defined as sites occurring within ±5 bp of another candidate. Relative to the primary-chromosome candidate set, this step removed approximately 7.6 million sites at the ≥1-cell threshold and approximately 269,000 sites at the ≥10-cell threshold. After the displayed filtering steps, 28,837,679 sites remained at ≥1 cell, 2,369,488 at ≥3 cells, 2,029,680 at ≥5 cells, and 1,185,224 at ≥10 cells. The concentration of removed sites within tightly spaced clusters implicates local alignment ambiguity, homologous sequence placement, and correlated sequence-context effects as major contributors to the recurrence-supported signal.

Our findings define both the strength and the limitation of recurrence-based analysis. Recurrence across independently processed cells substantially reduces the stochastic candidate space and preserves allele-specific signal at representative established variant loci. However, recurrence does not distinguish biological variants from systematic signals that are reproducibly generated across cells. The remaining loci should therefore be described as recurrence-supported candidates rather than validated mutations. Sequence placement, mappability, local clustering, and genomic context provide necessary orthogonal evidence for distinguishing recurrent biological variation from structured technical artifacts.

### 3. Ambiguity-aware filtering removes recurrent mapping artifacts while preserving genome-wide copy-number context

We next asked whether recurrent high-depth signals reflected biological variation or systematic mapping ambiguity. Genome-wide PARALOG_V3 residual-depth profiles were generated for TN1–TN8 after the primary filtering workflow. Exact genomic positions with retained depth ≥200 in at least two tumors were linked when separated by ≤10 kb. Candidate families were required to contain at least 10 shared positions and to be represented in at least four tumors. This procedure identified 43 recurrent peak families for sequence-level and mappability review.

Recurrence alone was not considered sufficient evidence that a locus was artifactual. Of the 43 recurrent families, 21 were classified as confirmed sequence-ambiguity loci, one was classified as a systematic-ambiguity locus requiring broader review, 20 remained unresolved, and one was retained as CNV-associated signal. Thirteen families were detected in all eight tumors, 11 of which were independently confirmed as ambiguity loci. Thus, cross-tumor recurrence strongly enriched for signals produced by sequence homology, but recurrence was used as a discovery and prioritization feature rather than as an exclusion criterion.

We subsequently constructed a conservative narrow mask containing 45 independently supported ambiguity intervals spanning 104,054 bp and applied the identical mask to all eight tumors. In TN1, 7,246 of 38,618 retained high-depth positions (18.8%) intersected the mask, leaving 31,372 positions. In TN8, only 7,550 of 797,508 positions (0.95%) were masked, leaving 789,958 positions (Fig. 3). Therefore, the extensive high-depth signal observed in TN8 was not driven predominantly by the confirmed ambiguity intervals.

**Figure 3.**
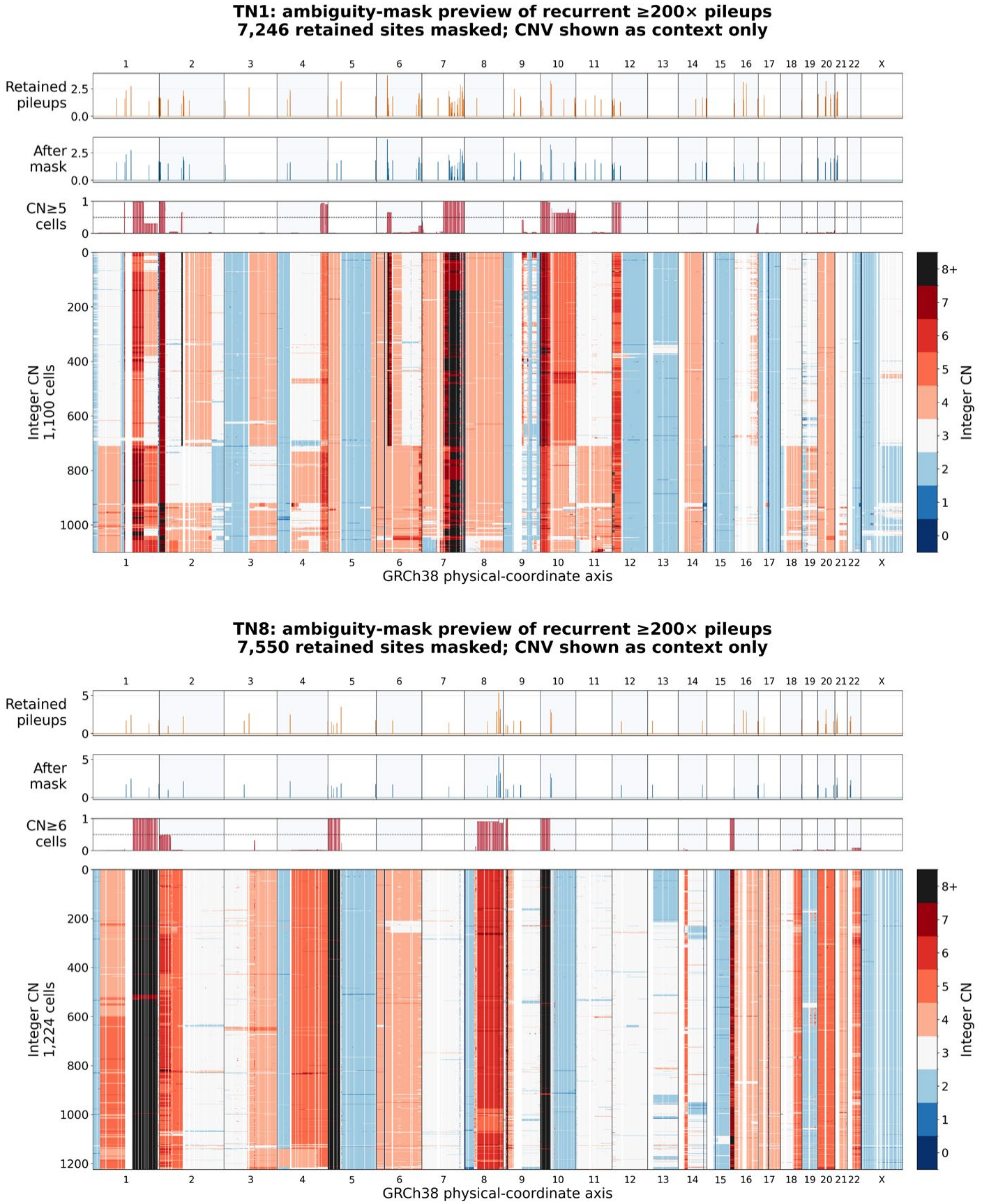
Ambiguity-aware filtering removes recurrent mapping artifacts while preserving genome-wide copy-number context. Genome-wide retained-depth profiles are shown for TN1 (top) and TN8 (bottom) before and after application of a conservative mask comprising 45 independently supported ambiguity intervals spanning 104,054 bp. Orange tracks show PARALOG_V3 positions with retained depth ≥200 before masking, and blue tracks show the corresponding profiles after masking. Red tracks show the fraction of cells exceeding the tumor-specific amplification threshold, and heatmaps show independently inferred cell-level integer copy number on the same GRCh38 physical-coordinate axis. In TN1, 7,246 of 38,618 positions (18.8%) were masked, leaving 31,372. In TN8, 7,550 of 797,508 positions (0.95%) were masked, leaving 789,958. Copy-number profiles are displayed as orthogonal structural context and were not used as a variant filter.

Application of the same mask to TN2– TN7 demonstrated that its effect depended on the tumor-specific distribution of high-depth positions rather than imposing a uniform reduction in signal (Fig. S2). The masked fraction was low in TN2 (8,013 of 4,214,467 positions; 0.19%) and TN4 (6,828 of 2,058,216; 0.33%), intermediate in TN5 (6,109 of 91,256; 6.69%), and substantially higher in TN3 (5,809 of 7,069; 82.18%), TN6 (3,218 of 4,076; 78.95%), and TN7 (2,945 of 3,747; 78.60%). These differences indicate that the residual extreme-depth layer in TN3, TN6, and TN7 was dominated by the independently confirmed recurrent ambiguity loci, whereas the much larger high-depth landscapes in TN2, TN4, and TN8 largely arose outside the conservative mask and therefore remain available for further biological and technical evaluation.

Single-cell CopyKit profiles were displayed on the same physical genome axis as an orthogonal structural reference and were not used to accept or reject candidate variants. Confirmed ambiguity loci generally appeared as narrow pileups recurring across tumors and across regions with different copy-number states, whereas biological CNV alterations formed broad, contiguous, cell-structured segments. The narrow mask selectively suppressed independently supported mapping-ambiguity signals without modifying the separately inferred CNV matrix or excluding unresolved and CNV-associated families. The analyses establish an ambiguity-aware filtering strategy that removes sequence-placement artifacts supported by independent evidence while retaining unresolved and copy-number-associated signals for downstream analysis.

### 4. TN8 harbors a recurrent complex focal MYC amplicon with unresolved topology

We next asked whether the combined depth, copy-number, and recurrence framework could resolve a tumor-specific focal amplification at sequence-level resolution. Genome-wide analysis identified TN8 as an exceptional outlier at the MYC locus on chromosome 8. To determine whether the extreme TN8 MYC signal represented a tumor-specific focal event or one example of a broader cohort-wide amplification pattern, we integrated cell-level CopyKit estimates with direct BAM depth across TN1–TN8 and annotated the genomic content of the principal high-copy driver-containing regions (Table 1; Fig. 4). This analysis distinguished four architectures: an extreme focal MYC amplicon in TN8, a compact 19q12 amplicon containing CCNE1 in TN2, a regional 10q26 amplicon containing FGFR2 in TN5, and a broad 8q amplification containing MYC in TN4.

**Figure 4.**
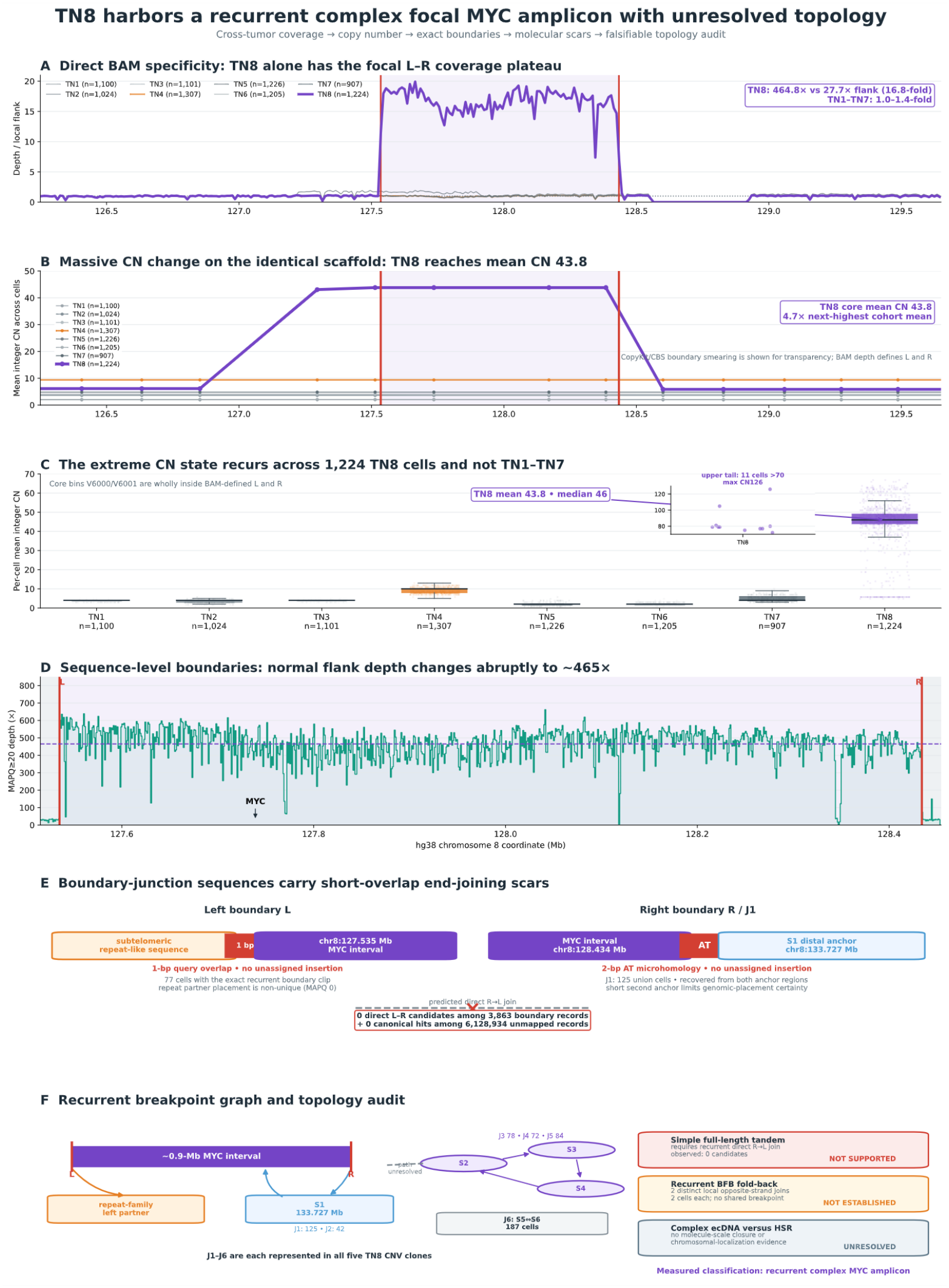
TN8 harbors a recurrent complex focal MYC amplicon with unresolved topology. **(A)** MAPQ≥20 BAM coverage identifies a sharply bounded TN8-specific plateau between L (chr8:127,534,982) and R (chr8:128,434,098). TN8 depth is 464.8× versus 27.7× in the local flank (16.8-fold); TN1–TN7 show only 1.0- to 1.4-fold enrichment. **(B)** CopyKit220/CBS profiles confirm a TN8 core mean copy number of 43.8, 4.7-fold above the next-highest cohort mean. CopyKit boundary extension reflects coarse binning; BAM depth defines L and R. **(C)** Core-bin copy number across 1,224 TN8 cells has a mean of 43.8 and median of 46. Eleven cells exceed CN 70 (maximum 126) and are displayed in the inset. **(D)** One-kilobase TN8 depth shows abrupt transitions between normal flanks and the approximately 465× MYC-containing plateau. **(E)** At L, the recurrent boundary clip is compatible with a 1-bp overlap with a non-uniquely placed repeat-family sequence. At R, J1 joins the MYC interval to chr8:133.727 Mb through 2-bp AT microhomology and occurs in 125 cells. Neither join contains an unassigned insertion. No direct L–R junction was found among 3,863 boundary records or 6,128,934 unmapped reads. **(F)** J1–J6 define recurrent connections between the MYC interval and co-amplified chr8 fragments; all occur in each of the five TN8 CNV clones. The direct R-to-L junction required for a simple full-length tandem repeat was not detected. Two distinct local fold-back candidates were each observed in only two cells and do not establish a recurrent breakage–fusion–bridge junction. The data establish a recurrent complex focal MYC amplicon, but ecDNA versus chromosomal HSR topology remains unresolved.

**Table 1.** Comparative architecture of high-copy oncogene amplifications across breast tumors. Amplification thresholds were defined as the tumor-specific baseline copy number (CN) plus two copies. Mean driver CN represents the mean cell-level CopyKit estimate across bins overlapping the driver locus. Chromosome background CN represents the median CopyKit CN across the corresponding chromosome. Direct BAM depths were calculated using primary, nonduplicate, nonsupplementary alignments with MAPQ ≥20. Depth fold changes were calculated relative to chromosome-wide backgrounds for TN8, TN2 and TN5, and the surrounding gained 8q segment for TN4. Sequencing depth provides orthogonal evidence of amplification and is not interpreted as absolute copy number. Amplified interval lengths represent the shared amplified segments, with the focal TN8 MYC amplicon defined using sequence-level BAM boundaries.

| **Tumor** | **Driver / locus** | **Mean driver CN** | **Amplification threshold** | **Cells amplified** | **Total cells** | **% amplified** | **Chromosome background CN** | **Regional CN** | **CN fold increase** | **Background depth (×)** | **Driver-locus depth (×)** | **Depth fold change** | **Amplified interval (Mb)** | **Architecture and amplified genomic content** |
|---|---|---|---|---|---|---|---|---|---|---|---|---|---|---|
| TN8 | MYC | 43.81 | CN ≥6 | 1,219 | 1,224 | 99.6 | 5.92 | 43.8 | 7.40 | 26.1 | 441.3 | 16.9 | 0.90 | Focal MYC amplicon; co-amplified noncoding loci include CASC11, PVT1, LINC02912, MIR1204–MIR1208; LINC00824 is partially included. |
| TN4 | MYC | 9.38 | CN ≥6 | 1,306 | 1,307 | 99.9 | 6.15 | 9.4 | 1.52 | 42.9 | 42.9 | 1.0 | 60.43 | Broad 8q amplification containing MYC. MYC depth matches the surrounding gained 8q segment; no focal depth step is present. |
| TN2 | CCNE1 | 11.66 | CN ≥5 | 987 | 1,024 | 96.4 | 2.98 | 11.7 | 3.91 | 33.2 | 177.8 | 5.4 | 3.90 | Multi-gene amplicon centered on CCNE1, with potential co-dependencies involving POP4, PLEKHF1 and TSHZ3. |
| TN5 | FGFR2 | 14.96 | CN ≥5 | 1,226 | 1,226 | 100 | 2.99 | 15.0 | 5.00 | 20.7 | 120.5 | 5.8 | 7.26 | Multi-gene 10q26 amplicon, with FGFR2 in its highest-copy tier. |

Depth background: chromosome-wide for TN8, TN2 and TN5; the surrounding gained 8q segment for TN4. CN background is chromosome-wide for all tumors.

TN8 was the clear focal-amplification outlier. The MYC region had a mean integer CN of 43.81 compared with a chromosome 8 background of 5.92, representing a 7.40-fold CN increase. A total of 1,219 of 1,224 cells (99.6%) met the tumor-specific amplification threshold of CN ≥6. Direct driver-locus depth was 441.3× compared with a chromosome 8 background of 26.1×, representing a 16.9-fold increase. At the sequence-defined boundaries, the broader L–R interval showed 464.8× mean depth compared with 27.7× in its local flanks (16.8-fold; Fig. 4A,D).

In contrast, TN4 carried a broad 60.43-Mb 8q amplification containing MYC. Mean MYC CN was 9.38, and 1,306 of 1,307 cells (99.9%) met the CN ≥6 amplification threshold. Relative to the chromosome 8 background CN of 6.15, MYC was increased 1.52-fold. However, the immediately surrounding 8q region had essentially the same copy number as MYC, and MYC depth did not form a focal peak within that region. The amplified interval was internally stepped and included UBR5, RAD21, SQLE, TRIB1, ASAP1, NDRG1, AGO2, PTK2, and numerous additional genes. TN4 therefore represents a broad 8q amplification containing MYC rather than a focal MYC amplicon.

The other high-copy events were regional multi-gene amplicons. In TN2, CCNE1 had a mean CN of 11.66 compared with a chromosome 19 background of 2.98, representing a 3.91-fold increase. A total of 987 of 1,024 cells (96.4%) met the CN ≥5 threshold. Direct CCNE1-locus depth was 177.8× compared with a chromosome background of 33.2×, representing a 5.36-fold increase. The 3.90-Mb shared 19q12 core contained nine protein-coding genes: UQCRFS1, VSTM2B, POP4, PLEKHF1, C19orf12, CCNE1, URI1, ZNF536, and TSHZ3. Thus, TN2 contains a compact multi-gene 19q12 amplicon centered on CCNE1 rather than an isolated CCNE1 amplification.

In TN5, FGFR2 reached a mean CN of 14.96 compared with a chromosome 10 background of 2.99, representing a 5.00-fold increase. All 1,226 cells met the CN ≥5 amplification threshold. Direct FGFR2-locus depth was 120.5× compared with a chromosome background of 20.7×, representing a 5.83-fold increase. The shared 7.26-Mb 10q26 interval was internally stepped. FGFR2 occupied the maximum-CN tier together with GRK5, RGS10, TIAL1, BAG3, INPP5F, MCMBP, SEC23IP, PLPP4, and WDR11, whereas a distal tier carried CN 12–13 and contained additional genes. These findings demonstrate that high driver dosage was not unique to TN8, but only TN8 combined extreme copy number with sub-megabase focality and abrupt sequence-level boundaries.

Direct BAM coverage defined the TN8 amplified interval as chr8:127,534,982–128,434,098 (hg38), spanning 899,117 bp. Coverage transitioned abruptly from normal chromosome 8 depth outside both boundaries to approximately 465× across the interval, without a broad loss of mappability at either edge (Fig. 4D). MYC was the only protein-coding gene within the interval. CASC11, PVT1, LINC02912, MIR1204–MIR1208, and additional noncoding-RNA loci were co-amplified, and LINC00824 was partially included.

Sequence-level junction analysis identified molecular scars at both TN8 boundaries (Fig. 4E). The left boundary joined repeat-family sequence to the MYC interval through a 1-bp overlap with no unassigned inserted bases. The right boundary junction J1 linked the MYC interval to a distal chromosome 8 anchor at approximately 133.727 Mb through 2-bp AT microhomology and no unassigned inserted bases. J1 and five additional recurrent junctions were represented across all five TN8 CNV clones, supporting a stable, clonally propagated complex amplicon architecture (Fig. 4F).

The available short-read data did not resolve the final physical topology. No direct left-to-right closure read was found among 3,863 boundary-associated records or 6,128,934 unmapped reads, arguing against the specific model of a simple full-length tandem repeat joined directly from R to L. Two local fold-back candidates were observed in only two cells each and did not establish a shared breakage-fusion-bridge junction. The data therefore establish a recurrent complex focal MYC amplicon but do not distinguish a complex extrachromosomal DNA structure from a chromosomally integrated homogeneously staining region.

### 5. NUMT-aware mitochondrial analysis recovers homologous sequence and reveals CNV-linked lineage markers

We next evaluated mitochondrial sequence variation as an orthogonal source of lineage information. Initial analysis of the TN1–TN8 collapsed BAMs using conventional stringent alignment filters produced a highly nonuniform chrM coverage profile. With MAPQ ≥30 and base quality ≥30, 26.0–37.2% of chrM positions had zero retained depth across the eight tumors. The losses were strongly concentrated in 46 intervals with competitive nuclear mitochondrial sequence (NUMT) placements, which spanned 4,150 bp (25.0% of chrM): 74.5–89.7% of positions within these intervals had zero depth under the stringent filter (Fig. 5A). The recurrence and genomic localization of these dropouts across tumors indicated alignment-assignment loss rather than physical absence of the corresponding mitochondrial sequence.

**Figure 5.**
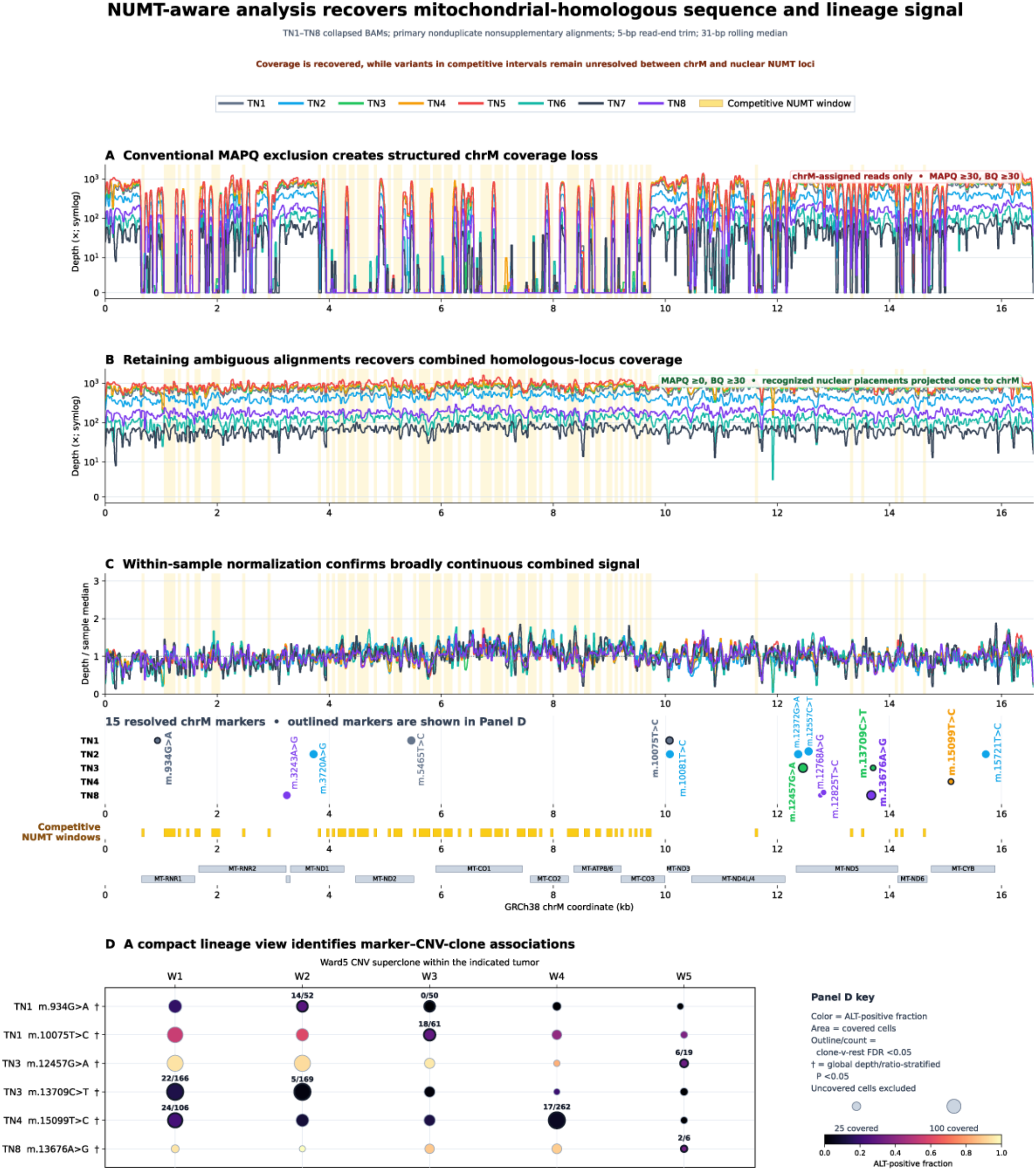
NUMT-aware analysis recovers mitochondrial-homologous sequence and lineage signal. TN1–TN8 collapsed BAMs were analyzed using primary, nonduplicate, nonsupplementary alignments with five-base read-end trimming; curves show 31-bp rolling medians. Yellow denotes 46 chrM intervals with competitive nuclear NUMT placements. (A) MAPQ ≥30/base-quality ≥30 chrM-assigned depth shows recurrent structured loss within NUMT-homologous regions. (B) Retaining MAPQ-0 reads at base quality ≥30 and projecting recognized nuclear placements once onto chrM restores combined homologous-locus coverage without assigning ambiguous reads to chrM or a NUMT. (C) Recovered depth normalized to the sample median. The track locates 15 resolved chrM markers, with outlined markers carried into Panel D; mitochondrial genes and NUMT intervals are shown below. (D) Six markers with significant global heterogeneity across Ward5 CNV superclones. Color represents the alternate-positive fraction among covered cells, and area represents covered-cell number. Black outlines and counts identify clone-versus-rest Fisher FDR <0.05; daggers indicate global P<0.05 from marker-depth- and chrM/autosomal-depth-stratified permutations. Uncovered cells were excluded.

We therefore retained ambiguous alignments (MAPQ ≥0) while maintaining base quality ≥30 and projected recognized nuclear placements once onto their homologous chrM coordinates. This NUMT-aware representation restored broadly continuous combined homologous-locus coverage, reducing the fraction of zero-depth chrM positions to 0–0.18% across TN1–TN8 (Fig. 5B). After normalization to each tumor’s median recovered depth, the profiles showed a similar genome-wide shape despite substantial differences in absolute mitochondrial read yield (Fig. 5C). This recovery does not uniquely assign ambiguous reads to chrM or a nuclear NUMT. Instead, it demonstrates that sequence evidence is present while sequence recovery, whereas locus-specific mitochondrial allele fractions were calculated only from chrM-resolved reads.

After aggregate-first filtering, 15 non-control-region chrM markers passed depth, bidirectional allele-support, distinct-fragment, read-position, and filter-stability criteria. These comprised three markers in TN1, five in TN2, two in TN3, one in TN4, and four in TN8; no final resolved marker passed in TN5–TN7. Aggregate chrM-resolved alternate fractions ranged from 4.23% to 94.9%, encompassing both low-fraction allele mixtures and near-homoplasmic mitochondrial genotypes. The genomic positions of all 15 markers are shown below the coverage profiles in Fig. 5. Reads in competitive NUMT intervals were retained for combined-coverage analysis but were not used to make locus-specific mitochondrial claims when their origin could not be resolved.

To determine whether the resolved mitochondrial markers carried lineage information, we compared marker detection with the five Ward5 CNV superclones independently within each tumor. Only cells covering the marker were included; cells without coverage were not treated as reference-negative. Six markers showed significant global heterogeneity across CNV superclones after permutation within site-depth and chrM/autosomal-depth strata: TN1 m.934G>A (P=2.0×10^-4), TN1 m.10075T>C (P=1.2×10^-3), TN3 m.12457G>A (P=1.0×10^-4), TN3 m.13709C>T (P=7.7×10^-3), TN4 m.15099T>C (P=1.0×10^-3), and TN8 m.13676A>G (P=3.9×10^-3; Fig. 5D).

The cell distributions defined specific lineage relationships. TN1 m.934G>A was enriched in W2 (14/52 covered cells versus 15/168 outside W2; FDR=0.019) and was not detected in W3 (0/50 versus 29/170; FDR=0.010). TN1 m.10075T>C was depleted in W3 (18/61 versus 135/254; FDR=0.013). TN3 m.12457G>A was present in most covered cells but markedly depleted in W5 (6/19 versus 330/353; FDR=9.6×10^-9), whereas TN3 m.13709C>T was enriched in W1 (22/166 versus 7/243; FDR=0.0027). TN4 m.15099T>C was enriched in W1 (24/106 versus 32/407; FDR=0.0026) and depleted in W4 (17/262 versus 39/251; FDR=0.013). TN8 m.13676A>G was depleted in W5 (2/6 versus 88/97; FDR=0.020), although this comparison was supported by only six covered W5 cells and should therefore be interpreted cautiously.

Supplementary Fig. S3 shows all 15 markers across the finer Ward15 analysis groups, ordered within the five Ward5 CNV superclones per tumor. These broad groups of nuclei with similar copy-number profiles are termed “CNV superclones.” Most high-fraction markers were broadly distributed across superclones with coverage at the corresponding loci, consistent with shared mitochondrial backgrounds. In contrast, the six markers significant in the global comparison showed enrichment or depletion in particular superclones. One additional local comparison, TN2 m.3720A>G in W1, met the clone-versus-rest FDR threshold (FDR=0.044) but lacked global support across all five superclones (stratified permutation P=0.090) and was therefore not promoted to the main panel. The results show that NUMT-aware treatment recovers sequence discarded by conventional MAPQ filtering and that a subset of locus-resolved mitochondrial markers provides lineage information concordant with independently inferred nuclear CNV structure. These associations support lineage tracking but do not establish functional selection, mitochondrial dysfunction, or precise per-cell heteroplasmy fractions in sparsely sampled whole-genome-amplified cells.

### 6. Integrated genomic features resolve tumor states and nominate testable therapeutic hypotheses

We next integrated copy-number, nuclear sequence and mitochondrial variation to determine whether REVEAL could resolve genomic states across and within tumors. Exact SNV and INDEL candidates declined sharply as the required recurrence increased from one to 50 independently processed cells (Fig. 6A,B). Although the magnitude of this collapse varied among tumors, it was observed consistently across TN1–TN8 and for both variant classes. This behavior distinguishes sparse, cell-restricted candidates from features reproduced across multiple cells and substantially reduces the sequence-feature space requiring downstream evaluation.

**Figure 6.**
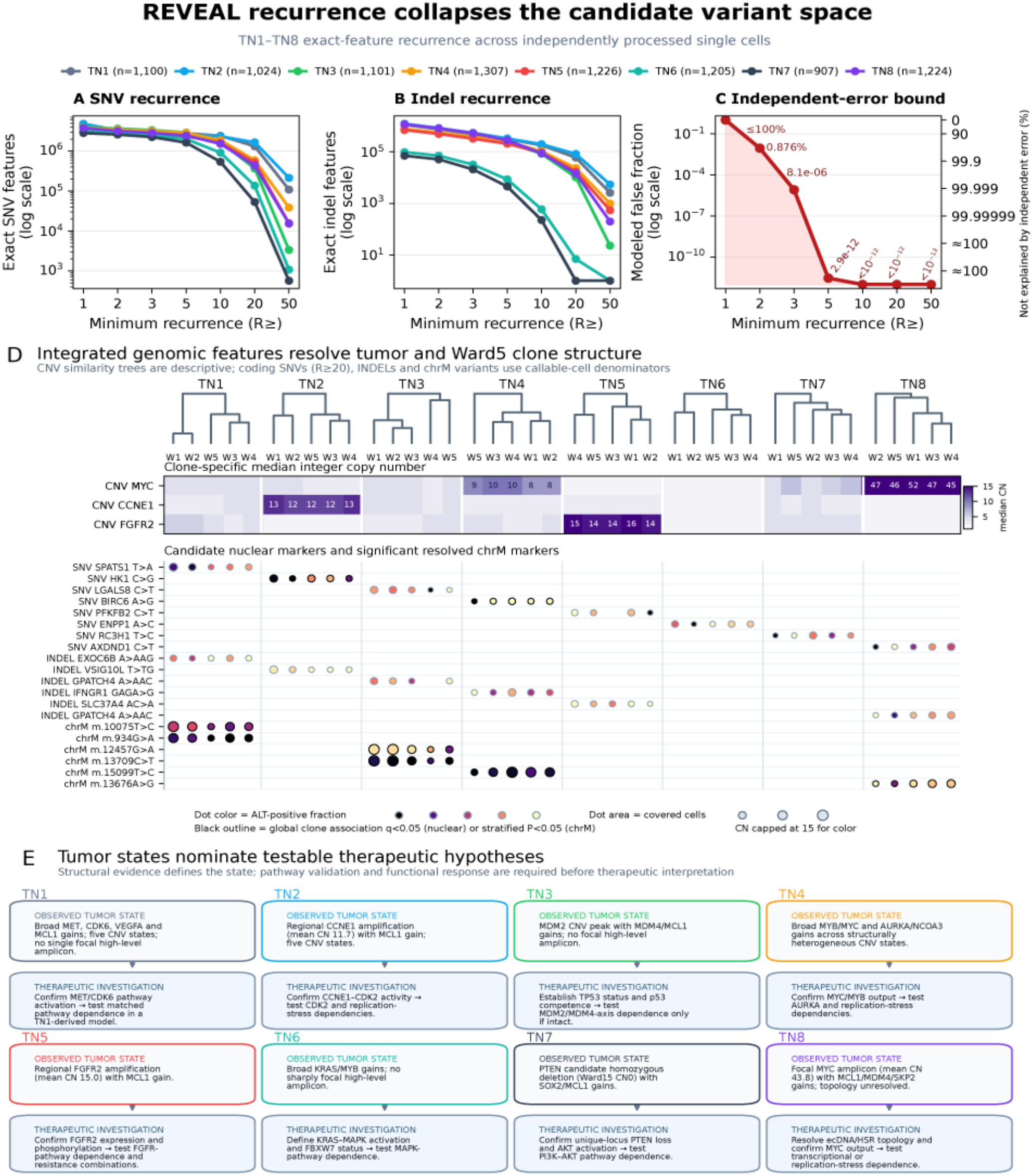
REVEAL recurrence resolves genomic states and nominates therapeutic hypotheses. (A, **B)** Exact SNV and INDEL features retained across TN1–TN8 as minimum recurrence increases from one to 50 cells. Recurrence sharply reduces candidate space while retaining shared features. **(C)** Upper bound on SNVs attributable to independent stochastic error, calculated using eligible-cell counts, 9.3 × 10^9 possible SNV alternatives and a conservative per-cell error probability of 2.13 × 10^−6. Shading shows the propagated 95% interval. The right axis reports the fraction not explained by independent error, not individual-call accuracy. Correlated mapping and amplification artifacts require orthogonal filtering. **(D)** CNV similarity defines five Ward5 groups per tumor. The heatmap shows clone-specific median copy number at MYC, CCNE1 and FGFR2; colors are capped at CN15, with actual values labeled. Recurrent coding SNVs, coding INDELs and significant resolved chrM markers are aligned to the same clone order. Dot color indicates ALT-positive fraction and area indicates covered cells; black outlines denote significant clone associations. These features are candidate lineage markers and not necessarily pathogenic. **(E)** Dominant tumor states are paired with testable therapeutic investigation paths requiring genomic confirmation, pathway assessment and functional testing. These hypotheses are not treatment recommendations; genomic association alone does not establish drug sensitivity.

We modeled the maximum contribution of independent stochastic error using the number of eligible cells, 9.3 × 10^9 possible exact SNV alternatives and a conservative per-cell exact-feature error probability of 2.13 × 10^−6 (Fig. 6C). Under this model, the fraction attributable to independent error decreased from 0.876% at recurrence in two cells to 8.1 × 10^−6% at recurrence in three cells and became negligible at higher thresholds. These estimates represent an independent-error bound rather than the probability that an individual variant is correct. Correlated amplification errors, homologous-sequence misalignment and other systematic artifacts violate the independence assumption and therefore remained subject to the orthogonal ambiguity-aware filters described above.

To examine how the retained features relate to tumor organization, we aligned CNV-defined states with representative recurrent coding SNVs, coding INDEL candidates and locus-resolved chrM markers (Fig. 6D). Genome-wide CNV similarity defined five descriptive Ward5 groups within each tumor, while retaining substantial differences among the resulting 40 tumor–clone combinations. The aligned CNV tracks recovered the major amplification states, including CCNE1 amplification in TN2, broad MYC gain in TN4, FGFR2 amplification in TN5 and the extreme focal MYC amplicon in TN8.

Recurrent nuclear and mitochondrial markers showed additional state-restricted patterns that were not captured by these three CNV loci alone. Thus, sequence-level features refined rather than replaced the structural relationships defined by genome-wide copy number.

We next cut each tumor-specific clustering tree at a deliberately selected resolution of 15 groups, yielding 120 Ward15 analysis groups across the eight tumors (Supplementary Fig. S3). Thus, 120 is a consequence of the chosen tree-cut resolution rather than an estimate that exactly 120 discrete biological states exist. Across 11,268 CNV bins, this representation revealed extensive variation within individual tumors, including differences nested within the broader Ward5 groups. Projection of 3,060 recurrent coding SNVs, 360 coding INDEL candidates and 15 finalized locus-resolved chrM markers onto the identical state order identified both broadly shared and state-restricted sequence patterns.

Missingness was retained explicitly: gray cells indicate that a feature was unobserved or lacked a callable denominator and were not interpreted as reference-negative. The concordant state restriction of selected CNV, SNV, INDEL and chrM features supports a layered model in which structural alterations define a major genomic scaffold and sequence variants provide additional resolution of cellular ancestry and diversification.

Finally, we used the integrated profiles to nominate tumor-specific investigation paths (Fig. 6E). These included MET–CDK6 pathway dependence in TN1, CCNE1–CDK2 and replication-stress dependence in TN2, evaluation of the MDM2/MDM4–p53 axis in TN3, AURKA/MYC-associated replication stress in TN4, FGFR2 pathway dependence in TN5, KRAS–MAPK signaling in TN6, PI3K–AKT dependence following confirmation of the candidate PTEN loss in TN7, and MYC-associated transcriptional or replication stress after resolving the TN8 amplicon topology. These paths are testable hypotheses requiring confirmation of the genomic event, target expression or pathway activity, and functional response in an appropriate tumor-derived model. They are not treatment recommendations, because genomic association alone does not establish therapeutic sensitivity.

## Discussion

We present REVEAL as a framework for reconstructing genomic structure from ultra-low-pass single-cell DNA sequencing by exploiting recurrence across independently sampled cells. Rather than requiring sufficient sequencing depth to comprehensively characterize each individual genome, REVEAL distributes measurement across large cellular populations and uses reproducibility across cells as an independent axis of evidence. In this framework, the unit of confidence shifts from the read toward the cell and, ultimately, toward the structure of the cellular population. Applied to 9,094 cells from eight primary breast tumors, REVEAL recovered multiple dimensions of genomic variation—including copy-number states, recurrence-supported SNVs and INDELs, focal amplification architecture, and mitochondrial lineage markers—and integrated these features into a common representation of tumor genomic state.

The conceptual distinction is analogous to the evolution of geographic maps. Early maps identified major landmarks but incompletely represented the landscape connecting them. Modern maps integrate enormous numbers of observations into a common coordinate system, allowing relationships among landmarks to be understood and the landscape to be navigated. Cancer genomics has undergone an analogous increase in molecular resolution, but an important tradeoff remains between molecular depth and cellular scale. Bulk sequencing can characterize tumor genomes at extraordinary depth while collapsing the cellular relationships from which those genomes arose. Single-cell genome sequencing restores cellular identity, but high sequencing requirements for nucleotide-level analysis have historically constrained the number of cells examined. REVEAL explores a complementary strategy: rather than attempting to make every cellular genome complete, sufficiently large populations of sparse genomes can collectively reconstruct the organization of the tumor.

This approach builds upon decades of advances in genome measurement. Multiple-displacement amplification developed by Dean, Lasken and colleagues established a foundation for generating broadly representative genomic DNA from limiting material [21, 22], while subsequent improvements in amplification uniformity and fidelity progressively increased the resolution achievable from individual cells [23–25, 32, 33]. In parallel, landmark cancer-genome studies by Ley, Mardis and colleagues demonstrated the power of whole-genome sequencing to reveal previously unrecognized somatic alterations and mutations [16, 17]. REVEAL addresses a complementary dimension of this problem: whether genomic resolution can also be gained by increasing the number of independently sampled cellular genomes when each is observed sparsely. Zhang and colleagues provided an important precedent, demonstrating that independent amplification across cells provides complementary genomic sampling and that, at a fixed sequencing effort, distributing reads across many cells improved population-level allelic and variant recovery relative to deeper sequencing of fewer cells [30]. Alves and Posada subsequently demonstrated that this tradeoff extends across multiple single-cell cancer datasets, while showing that increasing sparsity at lower depth ultimately limits conventional individual-cell genotyping and clonal reconstruction [31]

There is precedent for this strategy in single-cell transcriptomics. Pollen, Nowakowski and colleagues, including members of the present study, demonstrated that low-coverage single-cell mRNA sequencing could recover cellular heterogeneity and biologically meaningful populations despite sparse individual transcriptomes [4]. Subsequent high-throughput approaches extended this principle to increasingly large cell populations [29, 34]. These studies established that completeness of every individual cellular measurement is not necessarily required to recover the biological organization of a population. The present results extend this principle to the genome, where sparse observations present the additional challenge of distinguishing genuine sequence variation from amplification, sequencing, and alignment error.

Recurrence provides a statistical mechanism for extending this population-sampling principle into the ultra-low-pass regime. Whereas Zhang and colleagues used recurrence across independent libraries as a census criterion for variant detection [30], REVEAL evaluates progressive cellular recurrence as an analytical signal axis: the number of independently processed cells containing the same exact feature. These dimensions are complementary. Increasing sequencing depth or effective read length increases the probability that an individual cell contributes information at a genomic locus, whereas increasing cell number expands both population sampling and the number of independent opportunities to observe a recurrent feature. Under a simple sampling model, this relationship is described by **P**=1−*e^−RL/G^* where R is the number of reads per cell, L is the effective sequenced length per read or fragment, and G is the genome size (Supplementary Fig. S6). At the short-read lengths and approximately one million reads per cell used in the tumor datasets analyzed here, only a small fraction of cells are expected to contribute sequence information at any particular locus. Longer effective reads, increased depth, or additional cells each increase the number of informative cellular observations, but in different ways.

The consequence of acquiring independent cellular observations is illustrated in Supplementary Fig. S7. Under sparse sampling, the same exact amplification or sequencing error arising independently in multiple cells becomes increasingly improbable as recurrence increases. Accordingly, the theoretical contribution of independent stochastic error falls rapidly with the number of cells supporting the same exact feature (Supplementary Fig. S7A). The empirical recurrence distribution shows the corresponding behavior: observed SNVs contain a pronounced excess of higher-recurrence features relative to the stochastic-error model (Supplementary Fig. S7B). Consistent with these observations, candidate SNV and INDEL spaces collapsed sharply with increasing recurrence across all eight tumors, and under our independent exact-feature error model the expected stochastic contribution became extremely small at recurrence in three cells and negligible at higher thresholds. Together, Supplementary Figures S6 and S7 describe two linked components of the REVEAL framework: sparse sequencing determines the probability that individual cells contribute evidence at a locus, while recurrence across independently sampled cells provides an additional axis for distinguishing reproducible signal from stochastic error.

Recurrence, however, establishes reproducibility rather than biological authenticity. Systematic signals generated by homologous sequence, repetitive regions, or alignment ambiguity can recur across cells just as biological variants do. This distinction was directly evident in localized recurrent pileups, including a nuclear mitochondrial sequence to which abundant mitochondrial reads repeatedly aligned. Cross-tumor analysis similarly identified recurrent high-depth families enriched for independently demonstrable sequence-placement ambiguity. Recurrence therefore separated two classes of error: stochastic errors that rapidly disappear with increasing cellular support and systematic signals that persist and require orthogonal evaluation. Sequence-placement evidence, genomic context, local clustering, and copy-number structure were consequently used to distinguish these signals rather than assuming that recurrence alone established biological origin.

This distinction also exposed unexpected biological structure. In TN3, TN6 and TN7, most residual extreme-depth positions were attributable to confirmed ambiguity loci. In TN8, however, less than 1% of the extensive high-depth landscape intersected the same conservative ambiguity mask. The dominant remaining signal resolved into an approximately 899-kb focal MYC-containing amplicon with mean cell-level copy number of 43.8, approximately 465× direct sequence depth, abrupt sequence-level boundaries, and recurrent breakpoint connections represented across all five CNV-defined superclones. Comparison across tumors distinguished this architecture from the broad 8q amplification containing MYC in TN4 and regional CCNE1 and FGFR2 amplicons in TN2 and TN5. These observations are consistent with recent population-scale single-cell genome studies showing substantial cell-to-cell and clonal variation in high-level focal amplifications, including recurrent amplification of MYC and other oncogenes in breast and ovarian cancers [35]. Thus, removing reproducible technical structure did not eliminate extreme biological structure; it enabled the two to be distinguished.

The physical topology of the TN8 MYC amplicon remains unresolved. The available breakpoint evidence does not establish a simple tandem repeat, breakage–fusion–bridge product, extrachromosomal DNA circle, or chromosomally integrated homogeneously staining region. Funnell et al. similarly showed that high-level oncogene amplifications can arise within diverse and complex structural configurations, including fold-back-inversion-associated and interchromosomal architectures, with long-read sequencing required to resolve several such structures[35]. Longer reads or orthogonal structural measurements will be required to resolve this architecture. Nevertheless, the event illustrates how recurrence, direct depth, copy number, and breakpoint evidence can progressively constrain an unexpected genomic structure even from short, sparse single-cell sequencing data.

Importantly, the reconstructed tumor landscape was not reducible to a single variant class. CNV provided a dominant structural scaffold, while recurrent SNVs, INDEL candidates, and mitochondrial variants introduced additional dimensions of cellular state and lineage. At the selected Ward15 resolution, integration summarized the eight tumors in 120 analysis groups by construction, onto which 3,060 recurrent coding SNVs, 360 coding INDEL candidates, and 15 locus-resolved mitochondrial markers were projected. This resolution was used to inspect within-tumor heterogeneity and should not be interpreted as a biologically discovered count of discrete states. Sequence-level features both overlapped and subdivided CNV-defined populations, supporting a layered genomic architecture in which structural alterations define major population relationships while sequence variation provides additional resolution of ancestry and diversification.

Complete concordance should not be expected because CNVs, substitutions, INDELs, and mitochondrial variants arise through distinct molecular processes and potentially at different stages of tumor evolution. Their non-redundancy is therefore informative.

Mitochondrial variation provided a particularly interesting orthogonal lineage dimension. Conventional stringent mapping produced structured loss of mitochondrial sequence because homologous nuclear mitochondrial sequences competed for alignment. Explicit treatment of this ambiguity restored nearly continuous homologous-sequence representation while preserving uncertainty regarding locus of origin. Among loci subsequently resolved to chrM, several mitochondrial alleles were significantly enriched or depleted within independently defined CNV states in TN1, TN3, TN4, and TN8. These associations do not establish mitochondrial selection, dysfunction, or precise per-cell heteroplasmy in sparse WGA data, but demonstrate that mitochondrial variation can retain lineage information concordant with independently reconstructed nuclear genomic structure.

Importantly, this framework does not imply that cell number replaces sequencing depth. Rather, it changes the experimental trade space. Greater depth and longer effective reads increase locus-level information within each cell; greater cell number increases the number of independent genomes sampled, the opportunity for recurrence, and the representation of rare cellular populations (Supplementary Fig. S6). The TN1–TN8 datasets provide a stringent demonstration of this regime because they consist predominantly of only 36- or 50-bp single-end reads at approximately one million reads per cell. Despite this unusually sparse configuration, 9,094 independently sampled cells collectively supported reconstruction of CNV states, recurrence-supported nuclear sequence variation, mitochondrial lineage markers, and focal amplification architecture.

The low sequencing requirement also has a direct economic consequence. At approximately one million reads per cell, the NGS component can be approximately $0.06–$0.35 per cell, depending on sequencing platform, read configuration, flow-cell utilization, and sequencing cost assumptions. These values refer specifically to sequencing and not to cell isolation, whole-genome amplification, library preparation, or computational analysis. Nevertheless, the reduction in sequencing requirement substantially changes the practical scale of single-cell genome analysis. Thousands to tens of thousands of cells can potentially be examined within sequencing budgets that would otherwise support far fewer deeply sequenced single-cell genomes. In REVEAL, this economic advantage is directly coupled to the measurement principle: reducing sequencing expenditure per cell permits sequencing capacity to be distributed across a larger cellular population, thereby increasing both biological sampling and the number of independent observations available for recurrence-based inference.

The use of an independently generated dataset was also an intentional aspect of the study design. REVEAL was initially developed using internally generated single-cell data, but evaluating the framework exclusively on data produced with our own amplification chemistry would make it difficult to distinguish analytical performance from chemistry-specific performance. TN1–TN8 were generated independently, using a different experimental workflow and without optimization for REVEAL. Recovery of recurrence-supported sequence variation, CNV structure, focal amplifications, mitochondrial lineage information, and integrated genomic states from these data therefore supports portability of the analytical principle beyond a single amplification method. This does not establish equivalence across whole-genome amplification chemistries, but demonstrates that the framework is not intrinsically dependent on the chemistry in which it was developed.

Population-scale sampling may also alter the consequences of amplification nonuniformity. Zhang and colleagues showed that allelic and amplification biases can be substantially independent across single-cell genomes and that incomplete representation within one amplified genome can therefore be compensated by independent sampling of others[30]. Their results demonstrated that, for population-level recovery of shared variants, distributing a fixed sequencing effort across many independently amplified cells can outperform deeper sequencing of fewer individual-cell libraries. This does not eliminate amplification bias or diminish the value of improved whole-genome amplification chemistry, particularly when comprehensive individual-cell genotyping is required. Rather, it suggests that amplification uniformity may be less limiting for population-level inference when biases are predominantly stochastic and independent across cells.

Population-scale genomic reconstruction also produces a large information space. Across TN1–TN8, 25,285,751 exact nuclear SNV and INDEL recurrence records were supported by at least three cells, with 5,272,391 persisting at recurrence in at least 20 cells. Following annotation and feature selection, the integrated atlas contained 14,703 analysis-ready genomic features projected across 120 Ward15 analysis groups defined by the selected 15-group-per-tumor tree cut, comprising 1,764,360 feature–group relationships. These values represent different and overlapping analytical units rather than independent mutation counts or a biologically inferred number of states, but illustrate the dimensionality created by population-scale genomic analysis.

Organizing these measurements into a structured genomic atlas creates opportunities for systematic computational interrogation. Statistical learning, large language models, and other AI-assisted approaches could potentially navigate relationships among genomic features, cellular states, genes, pathways, and existing biological knowledge to prioritize hypotheses for further investigation. Such approaches would not substitute for genomic confirmation or functional experimentation. Rather, they could provide a means of navigating an information space that becomes increasingly complex as cell number and molecular resolution increase, connecting population-scale measurement to experimentally testable hypotheses.

Several limitations remain. Ultra-low-pass sequencing leaves most individual cells unobserved at most nucleotide positions, making explicit callable denominators essential. Recurrence cannot eliminate correlated amplification artifacts or systematic alignment errors. INDELs remain particularly sensitive to alignment and repeat context, and the absence of matched-normal genomes prevents definitive classification of recurrent nuclear variants as inherited, somatic, or mosaic. CNV-defined Ward states represent genomic similarity rather than formal phylogeny, and the present cohort is limited to eight breast tumors generated using an early short-read sequencing configuration. Longer reads, modest increases in per-cell depth, additional cells, matched-normal sequencing, and orthogonal validation should progressively address these limitations (Supplementary Fig. S6).

The broader implication is that completeness in single-cell genomics need not require completeness of every individual cellular measurement. A useful map is not created by measuring every point with equal precision, but by acquiring sufficient observations to establish a coordinate system within which landmarks and their relationships can be understood. Similarly, individual genomes in an ultra-low-pass experiment remain sparse, but thousands of independently sampled cells can collectively define a population-level genomic landscape. CNVs establish broad structural features, recurrent nuclear variants provide additional coordinates, mitochondrial variation can preserve lineage information, and focal events such as the TN8 MYC amplicon can be placed within their cellular context.

REVEAL reframes sparse single-cell genome sequencing from a problem of incomplete individual genomes into one of single-cell population-scale genomic reconstruction. Recurrence provides the enabling statistical axis; the resulting genomic atlas provides the map. As these maps increase in scale and resolution, computational approaches may provide increasingly powerful means of navigating the relationships they contain. The objective is ultimately not simply to determine which genomic alterations are present, but where they reside within the cellular population, how those genomic states are related, and which relationships warrant experimental investigation.

## Methods

### Study design

REVEAL was evaluated using single-cell whole-genome sequencing data generated under three complementary settings. Single HG002 cells were used for technical evaluation of whole-genome amplification and low-pass sequencing. A public MDA-MB-157 (MB157) triple-negative breast cancer cell-line dataset comprising 986 analyzed cells was used as a large external benchmark for recurrence-based suppression of stochastic noise and characterization of systematic mapping artifacts (Fig. 2). The tumor analysis used previously published single-cell DNA-sequencing data from eight breast tumors (TN1–TN8), comprising 9,094 evaluable cells after reconstruction and quality control: TN1, 1,100; TN2, 1,024; TN3, 1,101; TN4, 1,307; TN5, 1,226; TN6, 1,205; TN7, 907; and TN8, 1,224. The tumor data were analyzed as an ultra-low-pass test of whether recurrence across independently processed cells can distinguish reproducible genomic features from stochastic observations. Analyses retained the number of evaluable or callable cells as the denominator; raw supporting-cell counts were not compared across tumors without accounting for unequal cell recovery.

### HG002 single-cell isolation and whole-genome amplification

Individual HG002 cells were isolated by fluorescence-activated cell sorting into 96-well plates containing 1.5 µl of cell buffer per well. Plates were centrifuged for 5 min at 1,500 rpm. Unless otherwise stated, subsequent reaction assembly was performed at room temperature. A 2.5-µl denaturation mixture was added and each well was adjusted to 5 µl, vortexed, centrifuged and incubated for 15 min. Five microliters of amplification mixture was then added to produce a 10-µl reaction. Reactions were incubated at 43.5 °C for 30 min; EvaGreen was included when real-time reaction monitoring was performed. Amplified DNA yields were approximately 1.5–2.5 µg per cell. Product lengths averaged approximately 9 kb and ranged from 1 to 14 kb. No-template controls were generally undetectable or yielded <100 ng.

### Library preparation and sequencing

Amplified HG002 DNA was converted to sequencing libraries using ligation-based dual-index adapters (IDT) followed by PCR amplification. Libraries were quantified by Qubit fluorometry and assessed by electrophoresis; the mean final library fragment length was approximately 320 bp. Libraries were sequenced on an Illumina platform. Nominal haploid genome coverage was calculated as sequenced bases divided by 3.1 Gb, accounting for read length and whether sequencing was single- or paired-end. HG002 libraries used paired-end sequencing. The TN1–TN8 public data [19] consisted predominantly of short single-end reads: alternate-supporting reads had a median length of 50 bp in TN1–TN5 and TN8 and 36 bp in TN6 and TN7. Consequently, similar read counts do not imply equivalent genomic coverage or locus callability.

### Public tumor data acquisition and cell identity

TN1–TN8 sequencing data were obtained from the NCBI Sequence Read Archive using the SRA Toolkit and organized by tumor and cell. Coordinate-sorted BAMs were analyzed either individually or as tumor-level collapsed BAMs. A collapsed BAM was considered suitable for cellular recurrence only when each read retained an unambiguous cell identifier in its read-group (RG) or SRR tag. Computational BAM collapse therefore combined reads for efficient locus discovery without combining cell identities. Allowed-cell manifests were reconciled against BAM read groups before analysis.

### MB157 public single-cell dataset

MB157, also designated MDA-MB-157, is a female human triple-negative breast cancer cell line. In the source study, the cell line was obtained from the Characterized Cell Line Core Facility at the University of Texas MD Anderson Cancer Center; its identity was confirmed by restriction-fragment-length-polymorphism analysis and sparse whole-genome sequencing, and it tested negative for mycoplasma. The Navin laboratory generated the public single-cell DNA libraries using Acoustic Cell Tagmentation (ACT). Briefly, individual nuclei were isolated by fluorescence-activated cell sorting into 384-well plates, lysed, directly tagmented with Tn5 transposase, amplified for 15–18 PCR cycles with well-specific dual indexes, pooled and sequenced as 50-bp single-end whole-genome libraries on an Illumina HiSeq 4000.

The MB157 data were obtained from the Minussi et al. study [19] under NCBI SRA BioProject PRJNA629885 and BioSample SAMN18202200. The archive contains 1,210 run-level MB157 libraries. At the time the Figure 2 analysis was performed, 986 libraries in the contiguous accession set SRR13893868–SRR13894853 had been downloaded and converted to BAM and were therefore included; the remaining 224 deposited libraries had not yet been downloaded and converted. This cutoff reflected analysis timing and data availability rather than a biological or quality-control exclusion. Each SRR run was treated as one cell. Reads were aligned to GRCh38 with BWA-MEM (v0.7.17), assigned an RG tag equal to the SRR accession, coordinate sorted and merged while retaining cell identity. Mapping statistics were calculated with samtools, and aggregate and per-cell nominal coverage were calculated from mapped 50-bp reads relative to a 3.1-Gb haploid genome.

For the Figure 2 collapsed-BAM candidate screen, sites required aggregate depth ≥3 and at least two non-reference observations. The complementary recurrence analysis began from permissive pileups and counted the number of distinct RG-defined cells contributing a non-reference observation at each genomic site; a cell contributed no more than one recurrence unit per site. Counts were summarized at recurrence thresholds of ≥1, ≥3, ≥5 and ≥10 cells. The displayed stepwise filters restricted the analysis to chromosomes 1–22 and X, excluded 1-kb hotspot bins containing ≥200 candidate positions, and removed locally clustered candidate sites lying within ±5 bp of another candidate. These MB157 analyses were used to illustrate suppression of stochastic observations and persistence of structured mapping artifacts; they were not used for the TN1–TN8 tumor atlas or its copy-number reconstruction.

### Alignment and preprocessing

Short reads were aligned to GRCh38 [36] using BWA-MEM (v0.7.17) [37, 38], and BAM conversion, coordinate sorting, merging and indexing were performed with samtools. Genome-wide nuclear analyses were restricted to chromosomes 1–22 and X unless otherwise specified. Candidate SNV and small-INDEL discovery used mapping quality (MAPQ) ≥20 and base quality ≥20, with base-alignment-quality adjustment disabled. Secondary, supplementary, duplicate and quality-failed records were handled according to the feature-specific analysis described below rather than by a single universal rule. Cell identity, mapping quality, alignment score, alternative-alignment tags, clipping, strand and read position were retained wherever available. Source BAMs and raw recurrence records were not altered by downstream filtering.

### Copy-number profiling

Copy number was reconstructed on a shared GRCh38 CopyKit [39] variable-bin scaffold containing 11,268 bins across chromosomes 1–22 and X, with a mean resolution of approximately 220 kb. For each cell, alignments with MAPQ ≥1 were counted by alignment start. Consecutive alignments sharing the same reference start were collapsed as positional duplicates, and reads were assigned only to bins explicitly containing the start coordinate. Counts were corrected for GC content by LOWESS smoothing (span 0.05), divided by the cell-wide mean and transformed to log2 ratios. Each cell was segmented independently using circular binary segmentation implemented in DNAcopy with alpha=0.0001, min.width=5, undo.splits=“prune” and undo.prune=0.05.

Segmented log2 ratios were back-transformed to linear relative ratios as 2^(segment mean), multiplied by the published tumor ploidy [19] and rounded to the nearest integer. The ploidies used were 3.45, 3.03, 3.44, 3.81, 2.65, 3.17, 3.15 and 3.95 for TN1–TN8, respectively. Baseline copy number was therefore three for TN1, TN2, TN3, TN5, TN6 and TN7 and four for TN4 and TN8. Amplification was defined as CN ≥5 for baseline-three tumors and CN ≥6 for baseline-four tumors. Copy-number recurrence was defined by the exact combination of genomic bin and non-neutral state, with the number of evaluable cells retained at every threshold.

### CNV-defined cellular states

Cells were clustered independently within each tumor using Ward linkage applied to every sixteenth integer-copy-number bin. Cutting each tumor dendrogram at five groups generated the descriptive Ward5 superclones used for the principal multimodal comparison. For higher-resolution display, the same tree was deliberately cut at 15 groups per tumor to generate Ward15 analysis groups nested beneath their Ward5 parent. The resulting total of 120 groups was therefore fixed by the selected resolution, not discovered as a natural number of biological states. These partitions summarize genomic similarity and were not interpreted as uniquely determined phylogenetic clones. Group-level copy number was reported as the median integer CN among member cells. All tumors were displayed on the same physical scaffold and integer-CN scale.

### Joint SNV and small-INDEL discovery

Candidate discovery was performed separately within each tumor using pooled, coordinate-sorted alignments followed by targeted read-group-aware genotyping. Pooled discovery required at least two alternate observations across the entire tumor at MAPQ ≥20 and base quality ≥20. This was a tumor-level candidate-entry criterion and did not require two alternate reads within every cell. Candidate alleles were represented by chromosome, position, reference allele, alternate allele and variant class. Small insertions and deletions were normalized to a common reference-based representation so that only equivalent exact alleles were combined.

For each candidate, targeted pileup recovered the supporting and callable read groups. A cell was counted as alternate-positive when it contained at least one qualifying observation of the exact allele, and each cell contributed no more than one recurrence unit regardless of within-cell read count. Cells with valid reference evidence, alternate evidence, ambiguous evidence and no callable coverage were retained as distinct categories. Recurrence was evaluated at R ≥ 1, 2, 3, 5, 10, 20 and 50 cells. Exact feature-by-cell records were retained from R ≥ 3; R1 and R2 were retained as aggregate counts only. The resulting SNV and INDEL collections are permissive recurrence evidence, not mutation burdens or final somatic call sets.

### Independent stochastic-error model

Quantitative recurrence estimates used the population-level binomial model rather than the p^k probability for a prespecified set of k cells. The upper bound on recurrence attributable to independent stochastic error was modeled for exact SNV features. The opportunity space was defined as three alternative bases at each of 3.1 × 10^9 genomic positions, producing 9.3 × 10^9 exact alternatives. The per-cell exact-feature error probability was conservatively estimated from the mean of five pilot candidate counts—19,890, 19,950, 19,770, 19,772 and 19,846— yielding 2.13 × 10^−6 per exact feature per cell. For each tumor and recurrence threshold \(k\), the expected number of independently recurring errors was calculated from the binomial upper tail using the tumor-specific number of eligible cells. Expected counts were summed across tumors and divided by the observed feature count. The 95% interval was propagated from the t-based confidence interval around the pilot mean. This calculation is an independent-error bound, not a posterior probability that an individual allele is correct; correlated amplification and mapping artifacts require separate evaluation.

### Ambiguity-aware sequence filtering

Raw recurrence was preserved as an immutable evidence layer. Mapping ambiguity was evaluated afterward using recurrent depth, exact read sequence and alignment-placement evidence. For the PARALOG_V3 analysis, observed candidate-read sequences were realigned against GRCh38 with all placements emitted. A sequence was considered directly ambiguous when an alternative alignment covered at least 80% of the query and scored within 15 alignment-score points of the best placement. This classification depended on sequence placement rather than genomic depth, copy number or proximity to a centromere.

Residual high-depth loci were screened systematically after read-level ambiguity filtering. A position was used as a seed when retained depth was ≥200 in at least two tumors. Seeds separated by ≤10 kb were joined into families, and primary candidates required at least ten shared positions and representation in at least four tumors. Recurrence alone was not used to exclude a family. Only families with independent sequence-placement support were classified as confirmed ambiguity. The resulting conservative mask comprised 45 narrow intervals totaling 104,054 bp and was applied identically to all tumors. Unresolved and CNV-associated families were retained for review. Exact ALT-supporting cells assigned to the direct ambiguity class were removed only from the derived clean recurrence view; source BAMs and raw recurrence were unchanged. Because allele-aware local realignment was not completed genome-wide for INDELs, INDEL ambiguity remained an explicit limitation.

### Variant annotation and clone association

Recurrent nuclear variants were intersected with GENCODE v45 [40] coding-sequence intervals. Coding INDEL candidates were additionally annotated for insertion or deletion length, homopolymer and repeat context, and equivalent-allele matches to dbSNP [41] build 157 and ClinVar [42]. Absence from these databases was not considered evidence of somatic origin. Without matched-normal sequencing, retained nuclear variants were described as recurrent or tumor-associated candidates rather than definitive somatic mutations.

For group association, only cells callable at the exact allele were included in the denominator. ALT-positive and reference/other callable cells were tabulated across Ward5 or Ward15 analysis groups, and heterogeneity was evaluated by a chi-square test when at least two groups were callable. Benjamini–Hochberg correction was applied within the relevant tumor and candidate set. Main-panel coding SNVs required recurrence R ≥ 20, at least 30 callable cells, a Ward5 ALT-positive-fraction range of at least 0.10 and exclusion from the confirmed ambiguity mask. INDELs were displayed as exploratory candidates after support, repeat-context, population-frequency and callability screening. Statistical association established group restriction, not pathogenicity or therapeutic actionability.

### Direct depth and focal-amplification analysis

Candidate cancer-gene amplifications were evaluated using both cell-level CopyKit CN and direct BAM depth. Direct depth used primary, nonduplicate, nonsupplementary alignments with MAPQ ≥20. Regional depth was compared with distal flanks chosen outside the altered segment rather than with immediately adjacent bins that could share the same broad gain. A locus was classified as focal only when a discrete local depth and CN step was present; high CN embedded within a chromosome-scale gain was described as broad or regional amplification.

For TN8 MYC, sequence-level boundaries were defined by the abrupt transition between normal-flank and amplified depth. Split and supplementary alignments, soft-clipped endpoints and recurrent breakpoint anchors were extracted while retaining the cell/read-group identifier. Junctions were collapsed by orientation and genomic anchor, and recurrence was counted across cells. Candidate graph edges required mapping support at both anchors. A cyclic structure required a closed path of compatible breakpoint edges; focal high copy, within-clone dispersion or a single end-to-start-like junction was not considered proof of ecDNA. The final classification therefore distinguished a recurrent complex focal MYC amplicon from demonstrated ecDNA, tandem-repeat or homogeneously staining region topology.

### Mitochondrial coverage and NUMT-aware analysis

Collapsed BAMs were screened on chrM using primary, nonduplicate, nonsupplementary and non-quality-failed alignments. Five bases were removed from each read end. Conventional chrM coverage used MAPQ ≥30 and base quality ≥30. Coverage curves were summarized with a 31-bp rolling median. Competitive nuclear mitochondrial-sequence (NUMT) placements were identified by aligning mitochondrial-homologous read contexts to the complete GRCh38 reference. Forty-six competitive intervals spanning 4,150 bp were retained as an explicit ambiguity track.

To measure sequence recovery without claiming locus of origin, the NUMT-aware coverage analysis retained MAPQ-0 alignments at base quality ≥30 and projected recognized nuclear placements once onto the homologous chrM coordinate. Reads were not counted repeatedly across every possible placement. This combined representation was used only for coverage recovery; variants within competitive intervals remained unresolved between chrM and the corresponding nuclear NUMT unless their sequence context preferentially supported chrM.

Aggregate chrM marker discovery required depth ≥30, at least five alternate observations, alternate fraction ≥1%, bidirectional support, multiple distinct fragments, stability across filter settings and exclusion of the unshifted control-region boundary (m.16024–m.576). Reference and alternate 50-bp contexts for finalized markers were required to align preferentially to chrM without a competitive nuclear placement within two alignment-score points. For lineage analysis, a cell was ALT-positive when at least one alternate read was observed, but only cells with coverage at the marker entered the denominator. Clone-versus-rest comparisons used two-sided Fisher exact tests with Benjamini–Hochberg correction. Global Ward5 heterogeneity was assessed by permutation within marker-depth and chrM-to-autosomal-depth strata. These analyses identify candidate lineage markers and do not establish mitochondrial dysfunction or precise per-cell heteroplasmy in sparsely sampled WGA products.

### Multimodal state integration

CNV, SNV, INDEL and resolved chrM features were projected onto a common tumor-specific Ward5 or Ward15 group order. Group-level CNV values were medians of member-cell integer copy numbers. Nuclear and mitochondrial sequence values were ALT-positive fractions among callable or covered cells. Missing denominators were retained as missing and were not converted to reference-negative observations. At the selected cut of 15 groups per tumor, the Ward15 atlas contained 120 analysis groups by construction, with 11,268 CNV bins, 3,060 recurrent coding SNVs, 360 coding INDEL candidates and 15 finalized locus-resolved chrM markers. Selected cancer-driver loci were included as orientation landmarks rather than as a comprehensive catalog of every gene within altered segments.

### Therapeutic hypothesis generation

Tumor-specific therapeutic investigation paths were based on dominant structural states and were treated as hypothesis-generating. A genomic alteration was not interpreted as evidence of drug sensitivity.

Proposed paths required orthogonal confirmation of the alteration, demonstration of target expression or pathway activity, and functional dependency testing in an appropriate tumor-derived model before therapeutic interpretation.

### Statistical analysis and reproducibility

All tests were two-sided unless otherwise specified. Multiple comparisons were controlled using the Benjamini–Hochberg false-discovery rate. Hierarchical clustering used Ward linkage; categorical clone associations used chi-square or Fisher exact tests as described above; and chrM global tests used stratified permutation. Analyses were performed in Linux using Python, R, BWA-MEM [37], samtools [38], bcftools [43, 44], pysam, DNAcopy, CopyKit reference bins, NumPy [45], pandas, SciPy [46] and Matplotlib. Versioned scripts, parameter files, intermediate tables, figure-source data and immutable raw recurrence releases were retained to distinguish candidate discovery from confidence-filtered and interpretive layers.

---

**Figure S1.**
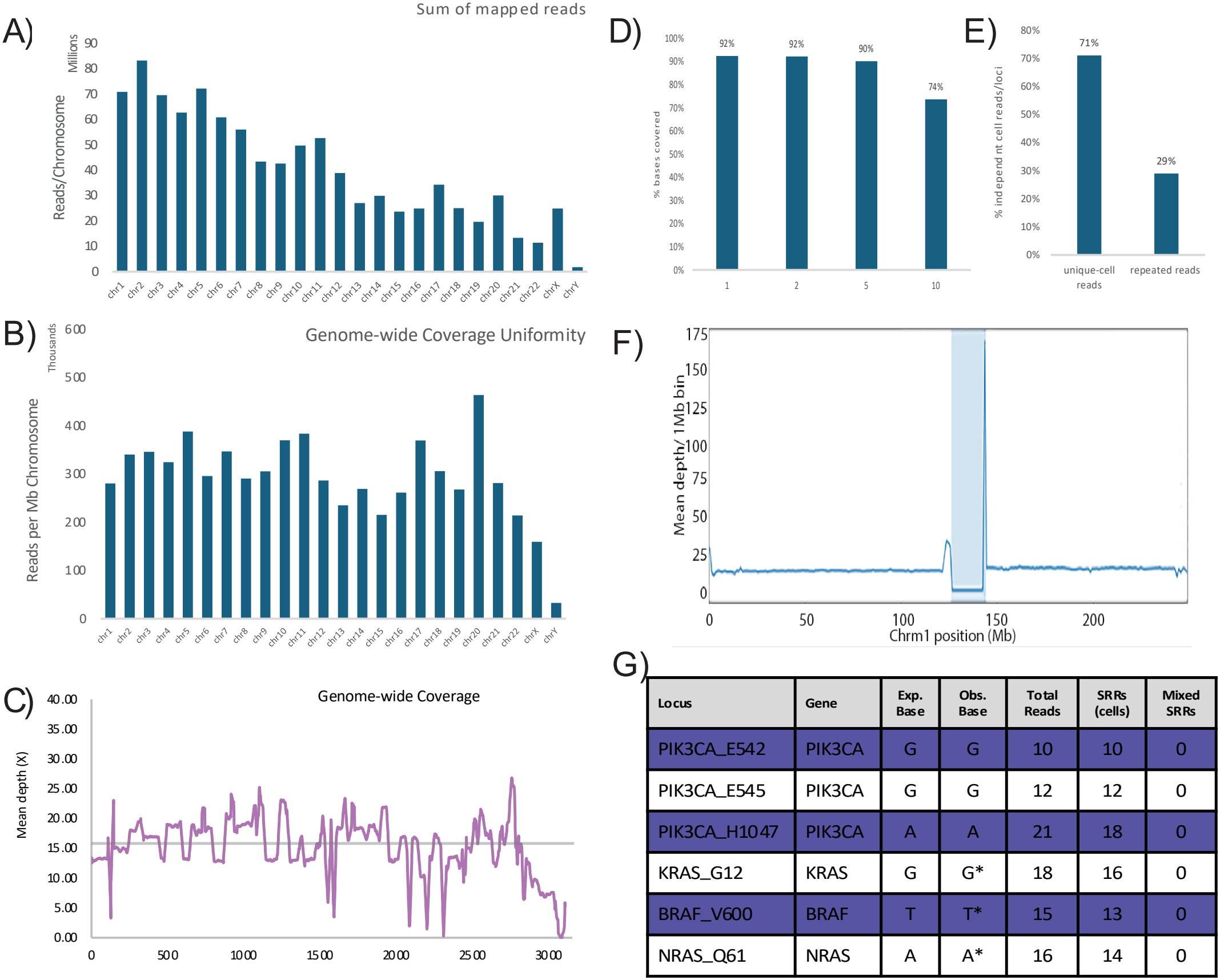
Data quality, coverage uniformity, and recurrence-resolved variant detection in low-pass single-cell sequencing. **A)** *Genome-wide read distribution.* Total mapped reads per chromosome aggregated across all cells. Read counts are broadly distributed across autosomes, reflecting genome-wide coverage. **B)** *Coverage uniformity.* Reads per megabase across chromosomes, demonstrating relatively uniform genome-wide representation with expected variability across regions. **C)** *Local coverage profile.* Representative genomic segment illustrating per-bin coverage variability across a chromosome. Signal fluctuations reflect stochastic sampling inherent to low-pass sequencing. **D)** Genome coverage breadth. Fraction of chromosome 1 bases covered at minimum aggregate sequencing depths of 1×, 2×, 5× and 10×. **E)** *Read origin distribution.* Proportion of reads derived from unique cells versus repeated observations, highlighting the contribution of independent cellular sampling to signal detection. **F)** *Depth profile across genomic region.* Mean read depth across chromosome 1 (1 Mb bins). A localized high-depth region is highlighted, consistent with recurrent or low-complexity genomic signal. **G)** *Recurrence-supported variant detection.* Representative loci showing recurrence-resolved variant calls across single cells. Table includes expected and observed bases, total supporting reads, number of cells (SRRs), and absence of mixed-cell artifacts.

**Supplementary Figure S2.**
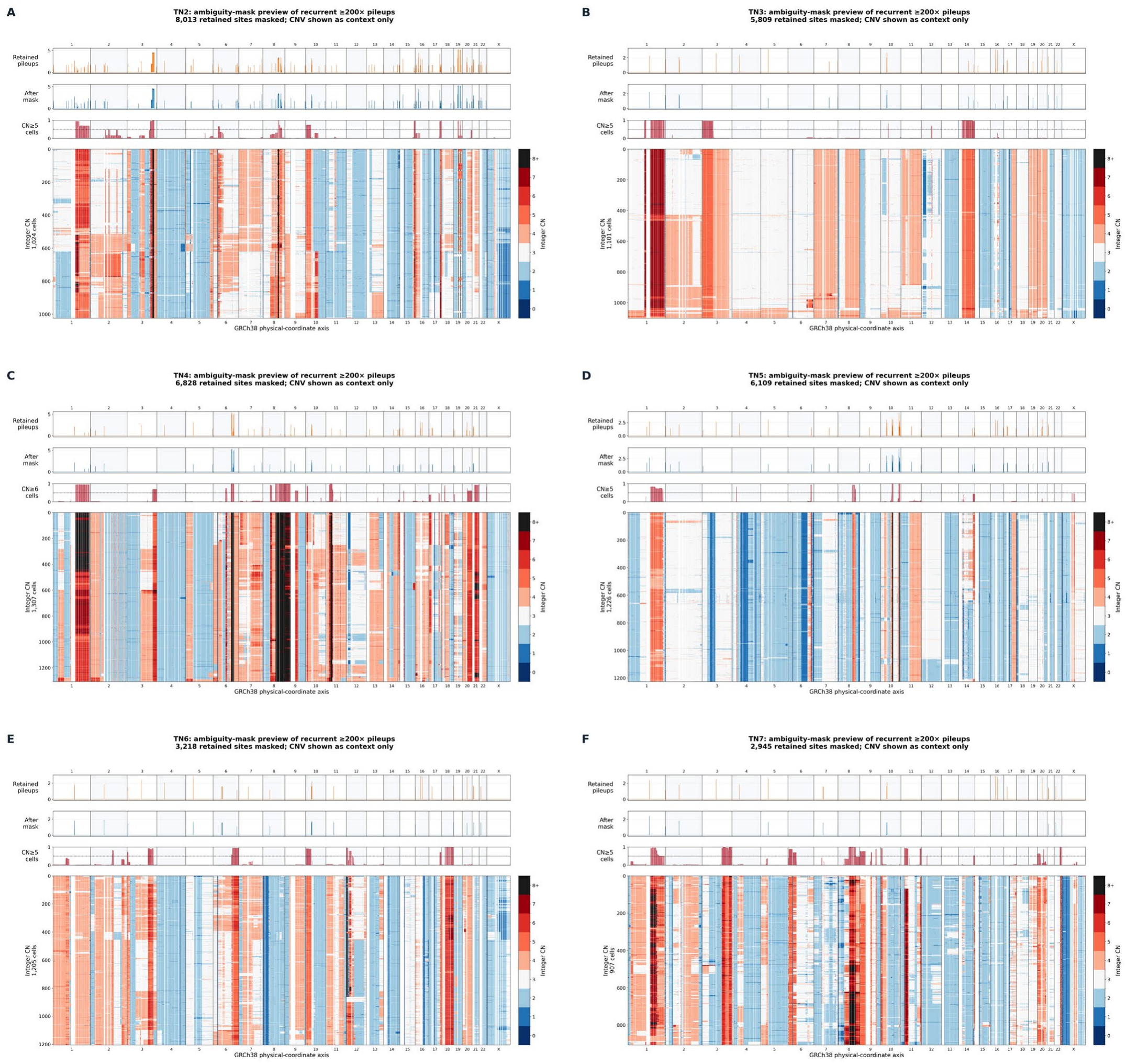
Application of a confirmed sequence-ambiguity mask across TN2–TN7. Genome-wide PARALOG_V3 retained-depth and single-cell copy-number profiles are shown for TN2 (A), TN3 (B), TN4 (C), TN5 (D), TN6 (E), and TN7 (F) on a common GRCh38 physical-coordinate axis. In each panel, the orange track shows the binned number of positions with retained depth ≥200 before masking, and the blue track shows the corresponding profile after application of the same conservative mask comprising 45 independently supported sequence-ambiguity intervals (104,054 bp total). Tracks are displayed as log10(1+n) pileup counts. The red track shows the fraction of cells exceeding the tumor-specific amplification threshold—CN≥5 for TN2, TN3, and TN5–TN7, and CN≥6 for TN4—with the dashed line indicating 50% of cells. The lower heatmap displays independently inferred CopyKit integer copy number for individual cells ordered by genome-wide CNV similarity; colors represent CN states from 0 to ≥8. The mask removed 8,013 of 4,214,467 retained positions in TN2 (0.19%), 5,809 of 7,069 in TN3 (82.18%), 6,828 of 2,058,216 in TN4 (0.33%), 6,109 of 91,256 in TN5 (6.69%), 3,218 of 4,076 in TN6 (78.95%), and 2,945 of 3,747 in TN7 (78.60%). These are retained-depth display-position counts, not recurrent-SNV counts. Copy-number profiles are shown as orthogonal genomic context and were not used to define or apply the sequence-ambiguity mask.

**Supplementary Figure S3.**
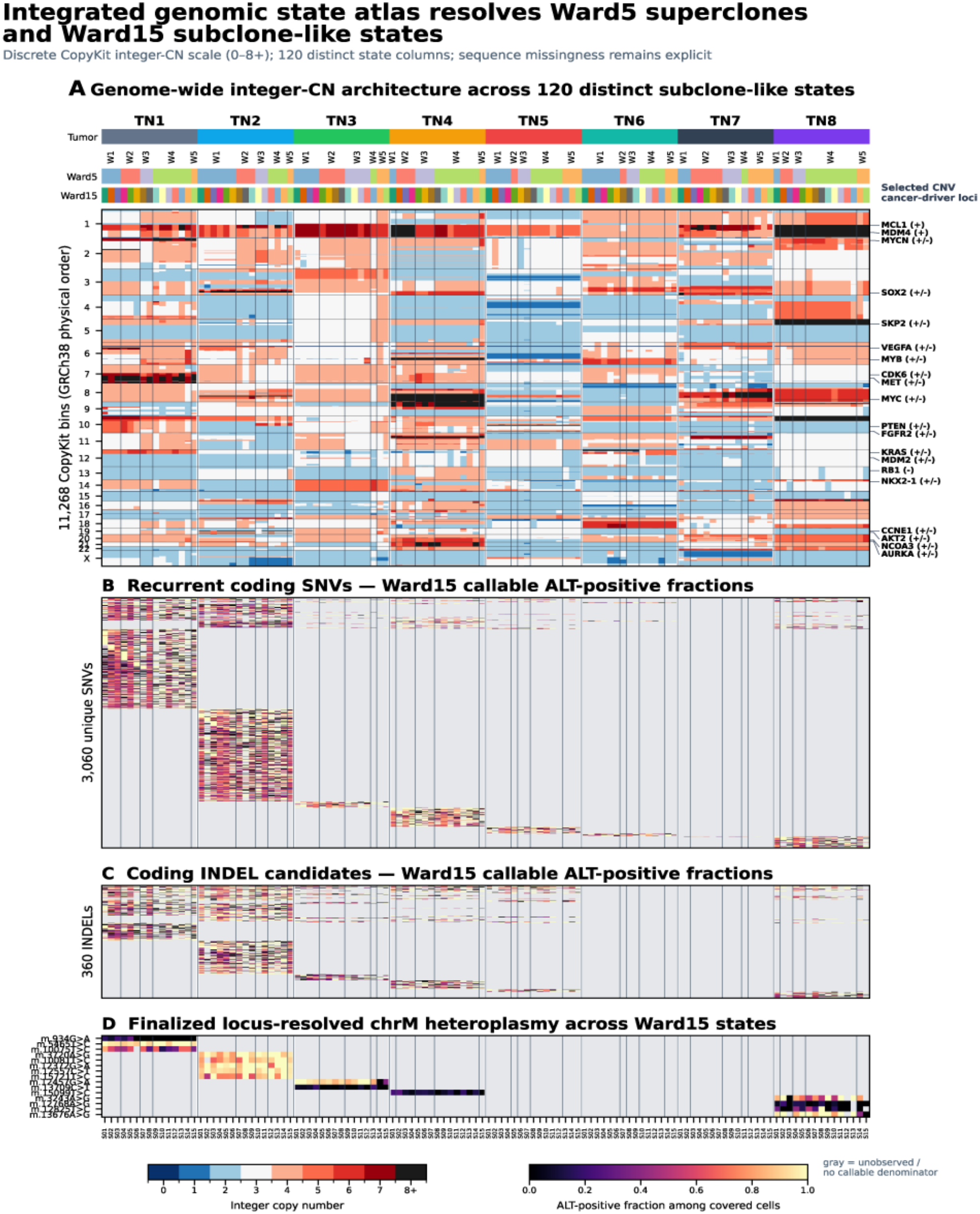
Integrated genomic state atlas resolves Ward5 superclones and Ward15 analysis groups. **(A)** Integer copy-number profiles across 11,268 genomic bins and 120 Ward15 analysis groups (15 per tumor by the selected tree cut), ordered within Ward5 superclones. Selected cancer-driver loci are annotated; +, − and +/− indicate recurrent gain, loss or bidirectional alteration across the cohort. **(B)** Callable ALT-positive fractions for 3,060 recurrent coding SNVs projected onto the same state order. **(C)** Corresponding distributions for 360 coding INDEL candidates. **(D)** ALT-positive fractions for 15 finalized, locus-resolved chrM heteroplasmy markers. Gray denotes an unobserved feature or absence of a callable denominator, not confirmed reference status. The aligned layers reveal extensive CNV heterogeneity and state-restricted nuclear and mitochondrial sequence variation.

**Supplementary Figure S4.**
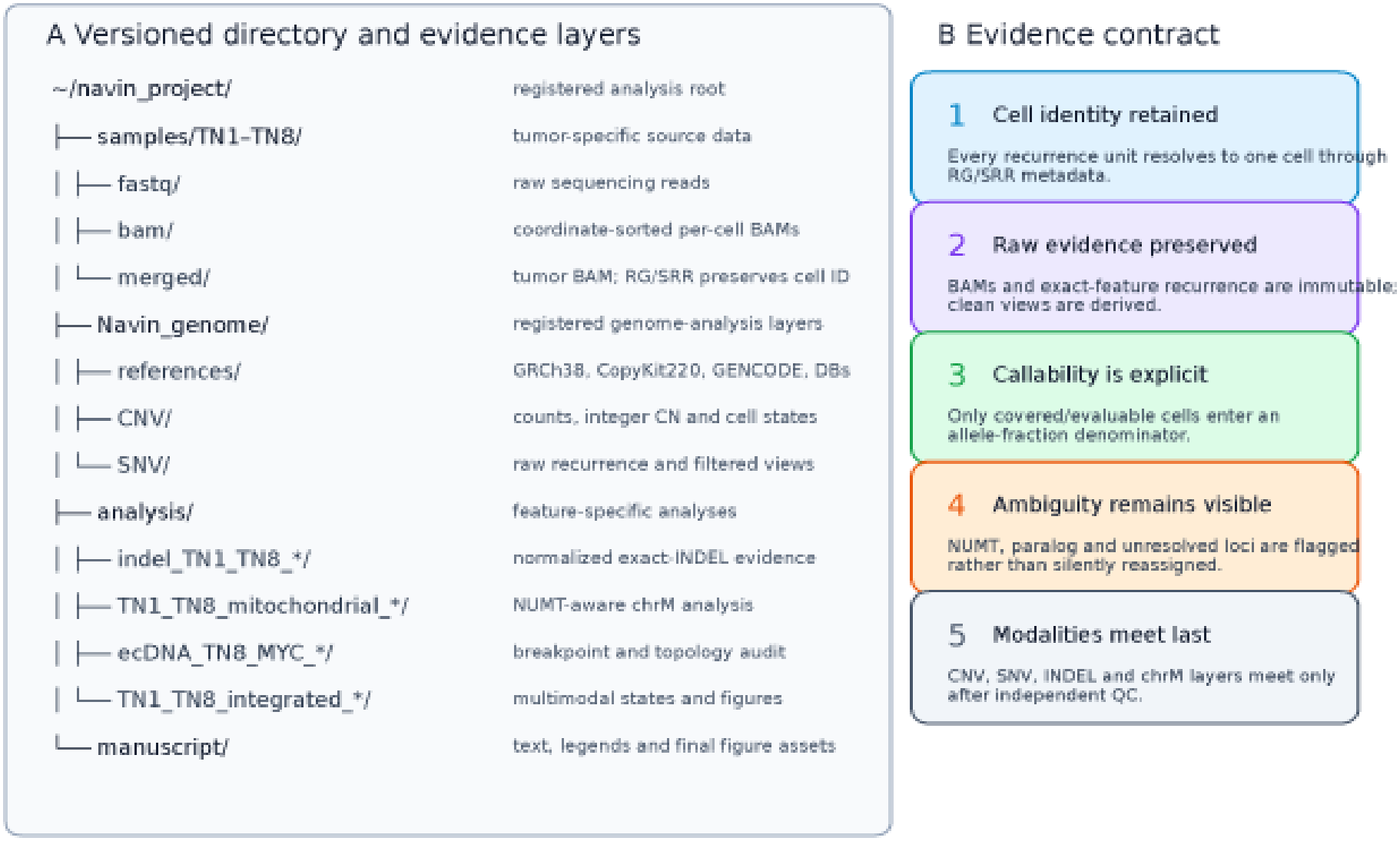
**Computational organization of the REVEAL workflow**. The representative directory tree separates raw reads and cell-resolved alignments from CNV, SNV, INDEL, mitochondrial and structural-variant analyses. Tumor-level BAMs retain RG/SRR cell identity, allowing pooled discovery while recurrence is counted across independent cells. Raw BAM and exact-feature evidence remain unchanged; ambiguity-aware and confidence-filtered outputs are stored as derived views. Feature layers are integrated only after modality-specific quality control, with callable-cell denominators, missingness and unresolved locus-of-origin retained explicitly. The tree is a logical summary rather than an exhaustive listing of every intermediate file.

**Supplementary Figure S5.**
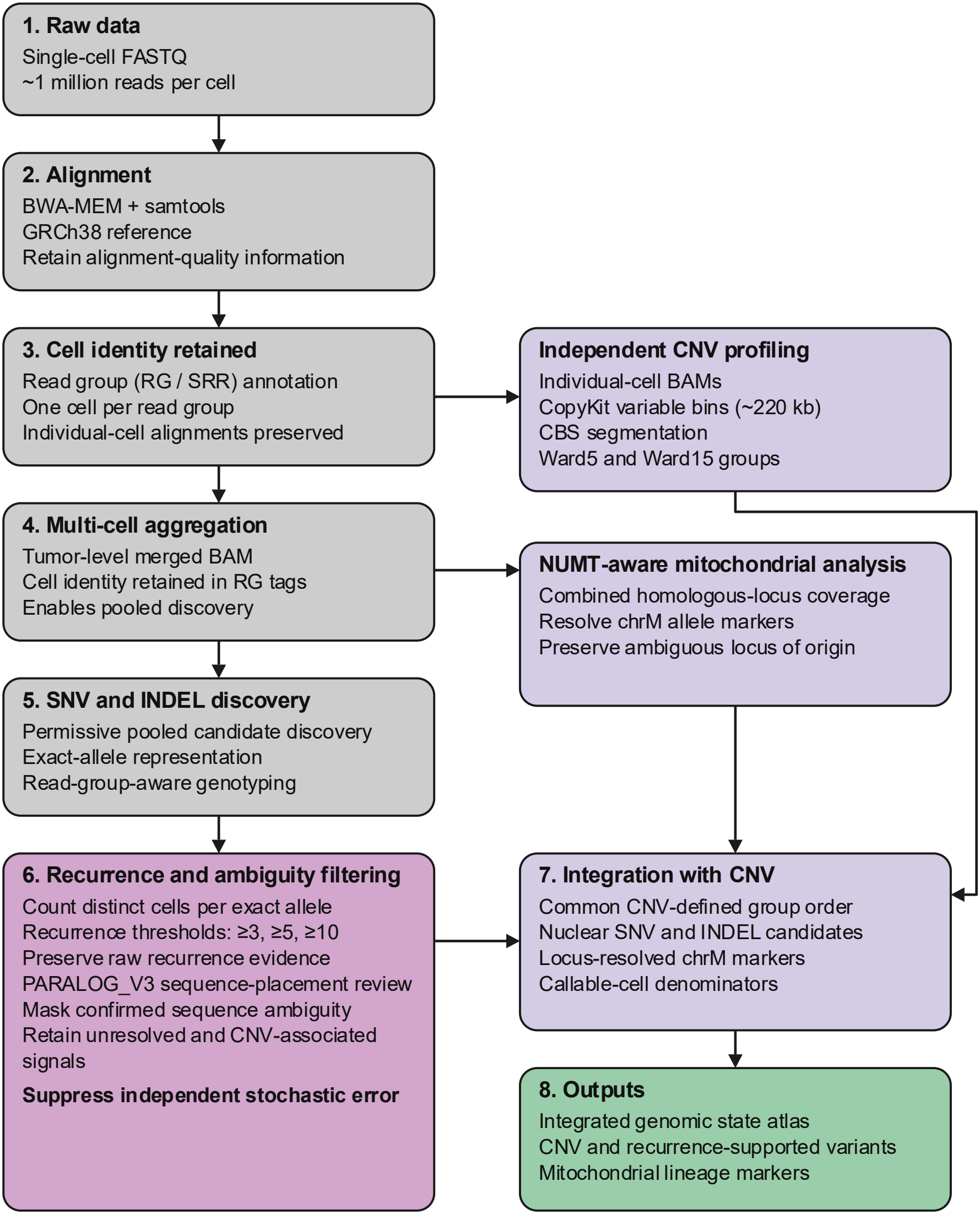
REVEAL computational pipeline for population-scale genomic reconstruction from low-pass single-cell sequencing. Schematic overview of the analytical workflow. Raw single-cell FASTQ data (∼1 million reads per cell) are aligned to the GRCh38 reference genome using BWA-MEM, retaining alignment-quality information and cellular identity through read group (RG) annotation. Individual-cell alignments are preserved for independent CNV profiling using CopyKit variable bins (∼220 kb), while tumor-level merged BAMs enable pooled SNV and INDEL discovery and NUMT-aware mitochondrial analysis. Nuclear variants are evaluated through progressive recurrence thresholds using a one exact allele–one cell counting strategy to suppress stochastic errors. PARALOG_V3 sequence-placement analysis identifies systematic mapping ambiguity, enabling conservative masking of confirmed artifacts while retaining unresolved and CNV-associated signals. Modality-specific filtering preserves the distinct analytical requirements of each genomic feature class. Recurrence-supported nuclear variants and locus-resolved mitochondrial markers are integrated with CNV-defined Ward5 and Ward15 groups using callable-cell denominators, generating a multidimensional genomic atlas of cellular populations.

**Supplementary Figure S6.**
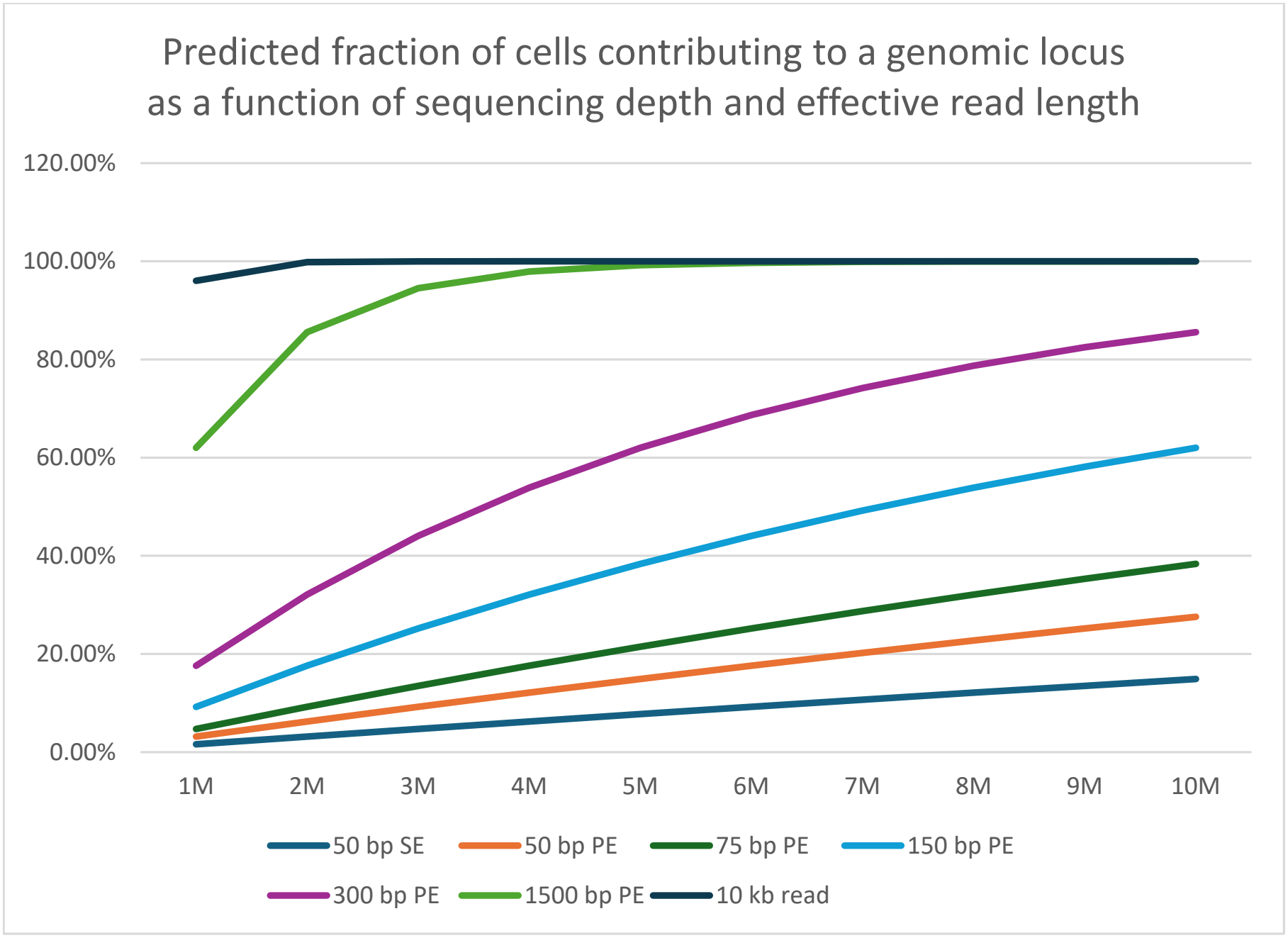
Relationship between sequencing depth, effective read length, and the fraction of cells informative at a genomic locus. The predicted fraction of cells contributing at least one read to a given genomic locus is shown as a function of sequencing depth (reads per cell) and effective sequenced fragment length. Curves were generated using a simple sampling model, where the probability that a cell is informative at a locus is given by *P* = 1 − *e*^−*RL/G*^, with *R* representing reads per cell, *L* the effective number of sequenced bases per read or fragment, and *G* the genome size (assumed here to be 3.1 Gb). Short-read configurations (e.g., 50–150 bp single- or paired-end) result in a relatively small fraction of cells contributing to any given locus under low-pass conditions, whereas longer effective fragment lengths substantially increase the number of independent cellular observations available for variant detection. These relationships provide a general framework for understanding how sequencing design influences the number of independent cells contributing evidence at each locus in recurrence-based analyses.

**Supplementary Figure S7.**
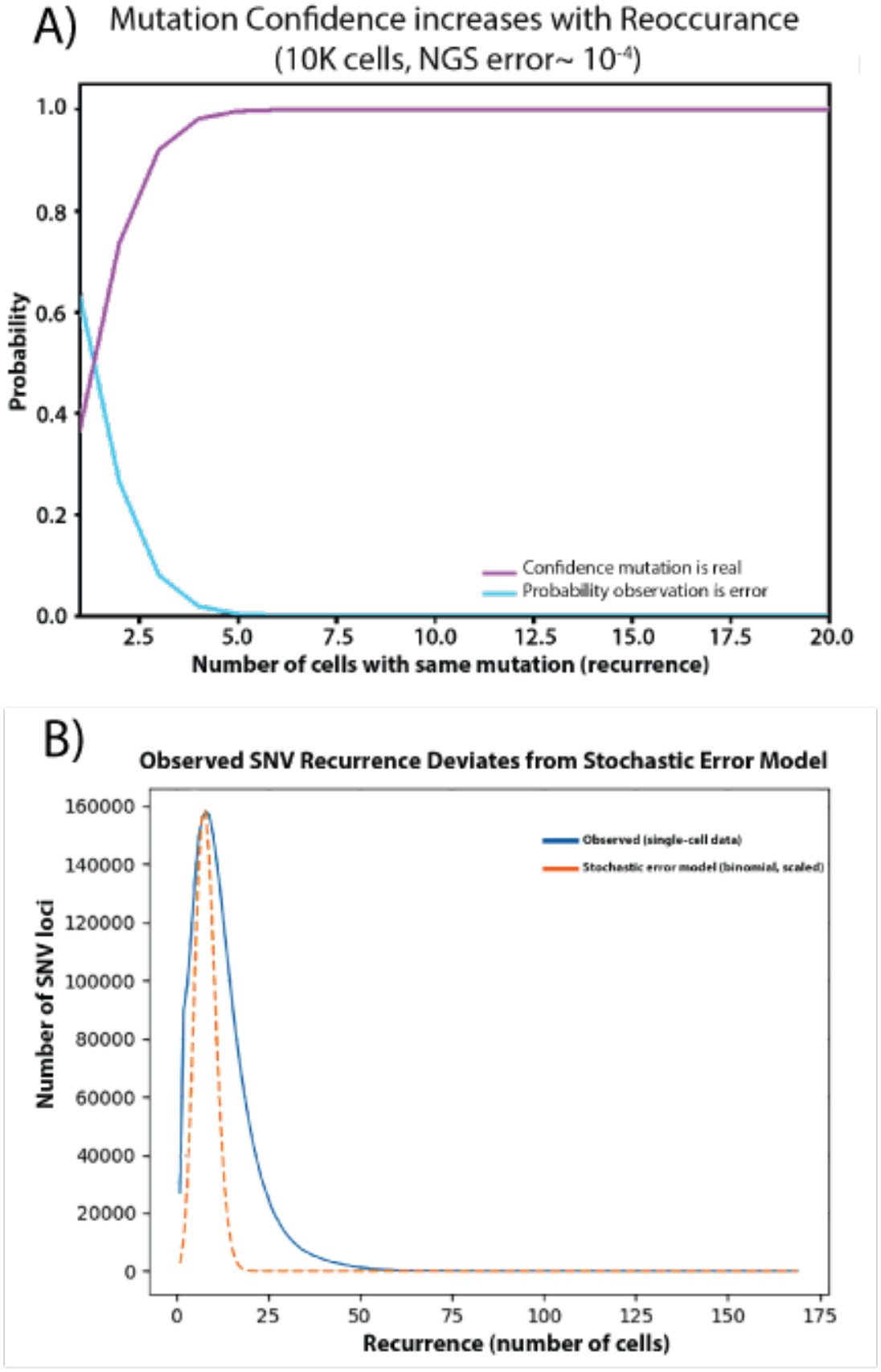
Conceptual and empirical basis of recurrence-based stochastic-error suppression in low-pass single-cell sequencing. (A) Conceptual illustration of the relationship between cellular recurrence and confidence in reproducible genomic signal. Under independent sampling, the probability of generating the same exact erroneous allele in (k) prespecified cells decreases exponentially as (q^k), where (q) is the per-cell probability of that error. This illustrates the fundamental principle underlying REVEAL rather than providing a calibrated probability of individual variant authenticity. Population-level recurrence probabilities, accounting for the number of evaluated cells, are quantified using the binomial upper-tail model in Figure 6C. (B) Observed SNV recurrence compared with the scaled stochastic-error model, demonstrating a pronounced excess of high-recurrence features relative to expectations under independent random error. Together, these analyses illustrate how cellular recurrence progressively distinguishes reproducible genomic signal from stochastic noise, while systematic sources of recurrence require orthogonal evaluation.

## References

1. Picelli, S. and, et al., Smart-seq2 for sensitive full-length transcriptome profiling in single cells. Nature Methods, 2013.

2. Nowakowski, T.J., Building blocks of the human brain. Science, 2018. 362(6411): p. 169.

3. Tang, F. and, et al., mRNA-Seq whole-transcriptome analysis of a single cell. Nature Methods, 2010.

4. Pollen, A.A. and, et al., *Low-coverage single-cell mRNA sequencing reveals cellular heterogeneity and* activated *signaling pathways in developing cerebral cortex*. Science, 2014. 343(6172): p. 1238410.

5. Elowitz, M.B., et al., Stochastic gene expression in a single cell. Science, 2002. 297(5584): p. 1183–6.

6. Spencer, S.L., et al., Non-genetic origins of cell-to-cell variability in TRAIL-induced apoptosis. Nature, 2009. 459(7245): p. 428–32.

7. Raj, A. and A. van Oudenaarden, Nature, nurture, or chance: stochastic gene expression and its consequences. Cell, 2008. 135(2): p. 216–26.

8. West, J.A., A.R. Buckpitt, and C.G. Plopper, Elevated airway GSH resynthesis confers protection to Clara cells from naphthalene injury in mice made tolerant by repeated exposures. J Pharmacol Exp Ther, 2000. 294(2): p. 516–23.

9. West, J.A., et al., Heterogeneity of clara cell glutathione. A possible basis for differences in cellular responses to pulmonary cytotoxicants. Am J Respir Cell Mol Biol, 2000. 23(1): p. 27–36.

10. West, J.A., et al., Inhaled naphthalene causes dose dependent Clara cell cytotoxicity in mice but not in rats. Toxicol Appl Pharmacol, 2001. 173(2): p. 114–9.

11. West, J.A., et al., Induction of tolerance to naphthalene in Clara cells is dependent on a stable phenotypic adaptation favoring maintenance of the glutathione pool. Am J Pathol, 2002. 160(3): p. 1115–27.

12. West, J.A., et al., *Repeated inhalation exposures to the bioactivated cytotoxicant naphthalene (NA)* produce *airway-specific Clara cell tolerance in mice*. Toxicol Sci, 2003. 75(1): p. 161–8.

13. Patel, A.P., et al., Single-cell RNA-seq highlights intratumoral heterogeneity in primary glioblastoma. Science, 2014. 344(6190): p. 1396–401.

14. Shalek, A.K., et al., Single-cell RNA-seq reveals dynamic paracrine control of cellular variation. Nature, 2014. 510(7505): p. 363–9.

15. Nowell, P.C., The clonal evolution of tumor cell populations. Science, 1976. 194(4260): p. 23–8.

16. Ley, T.J., et al., DNA sequencing of a cytogenetically normal acute myeloid leukaemia genome. Nature, 2008. 456(7218): p. 66–72.

17. Mardis, E.R., et al., Recurring mutations found by sequencing an acute myeloid leukemia genome. N Engl J Med, 2009. 361(11): p. 1058–66.

18. Navin, N., et al., Tumour evolution inferred by single-cell sequencing. Nature, 2011. 472(7341): p. 90–4.

19. Minussi, D.C., et al., Breast tumours maintain a reservoir of subclonal diversity during expansion. Nature, 2021. 592(7853): p. 302–308.

20. Wang, Y., et al., Clonal evolution in breast cancer revealed by single nucleus genome sequencing. Nature, 2014. 512(7513): p. 155–60.

21. Dean, F.B., et al., MULTIPLE DISPLACEMENT AMPLIFICATION in https://patentimages.storage.googleapis.com/e2/fa/a0/63af3187bdf6de/US6977148.pdf, USPTO, Editor. 2001, Qiagen: USA.

22. Dean, F.B., et al., Comprehensive human genome amplification using multiple displacement amplification. Proc Natl Acad Sci U S A, 2002. 99(8): p. 5261–6.

23. Zong, C., et al., Genome-wide detection of single-nucleotide and copy-number variations of a single human cell. Science, 2012. 338(6114): p. 1622–6.

24. Fu, Y., et al., *Uniform and accurate single-cell sequencing based on emulsion whole-genome* amplification. Proc Natl Acad Sci U S A, 2015. 112(38): p. 11923–8.

25. Chen, C., et al., Single-cell whole-genome analyses by Linear Amplification via Transposon Insertion (LIANTI). Science, 2017. 356(6334): p. 189–194.

26. Luquette, L.J., et al., Single-cell genome sequencing of human neurons identifies somatic point mutation and indel enrichment in regulatory elements. Nat Genet, 2022. 54(10): p. 1564–1571.

27. Nowakowski, T.J., et al., Spatiotemporal gene expression trajectories reveal developmental hierarchies of the human cortex. Science, 2017. 358(6368): p. 1318–1323.

28. Macosko, E.Z., et al., Highly Parallel Genome-wide Expression Profiling of Individual Cells Using Nanoliter Droplets. Cell, 2015. 161(5): p. 1202–1214.

29. Jaitin, D.A., et al., Massively parallel single-cell RNA-seq for marker-free decomposition of tissues into cell types. Science, 2014. 343(6172): p. 776–9.

30. Zhang, C.Z., et al., Calibrating genomic and allelic coverage bias in single-cell sequencing. Nat Commun, 2015. 6: p. 6822.

31. Alves, J.M. and D. Posada, Sensitivity to sequencing depth in single-cell cancer genomics. Genome Med, 2018. 10(1): p. 29.

32. Jiao, X., et al., *Structural alterations from multiple displacement amplification of a human genome* revealed *by mate-pair sequencing*. PLoS One, 2011. 6(7): p. e22250.

33. Li, J., et al., Accurate and sensitive single-cell-level detection of copy number variations by micro-channel multiple displacement amplification (μcMDA). Nanoscale, 2018. 10(37): p. 17933–17941.

34. Cao, J., et al., Comprehensive single-cell transcriptional profiling of a multicellular organism. Science, 2017. 357(6352): p. 661–667.

35. Funnell, T., et al., Single-cell genomic variation induced by mutational processes in cancer. Nature, 2022. 612(7938): p. 106–115.

36. Schneider, V.A., et al., Evaluation of GRCh38 and de novo haploid genome assemblies demonstrates the enduring quality of the reference assembly. Genome Res, 2017. 27(5): p. 849–864.

37. Li, H. and R. Durbin, Fast and accurate short read alignment with Burrows-Wheeler transform. Bioinformatics, 2009. 25(14): p. 1754–60.

38. Li, H., et al., The Sequence Alignment/Map format and SAMtools. Bioinformatics, 2009. 25(16): p. 2078–9.

39. Wang, J., et al., Delineating the copy-number substructure of metastatic tumors with CopyKit. Mol Cell, 2026. 86(2): p. 407–422.e6.

40. Frankish, A., et al., GENCODE reference annotation for the human and mouse genomes. Nucleic Acids Res, 2019. 47(D1): p. D766–D773.

41. Sherry, S.T., et al., dbSNP: the NCBI database of genetic variation. Nucleic Acids Res, 2001. 29(1): p. 308–11.

42. Landrum, M.J. and B.L. Kattman, ClinVar at five years: Delivering on the promise. Hum Mutat, 2018. 39(11): p. 1623–1630.

43. Danecek, P. and S.A. McCarthy, BCFtools/csq: haplotype-aware variant consequences. Bioinformatics, 2017. 33(13): p. 2037–2039.

44. Danecek, P., et al., Twelve years of SAMtools and BCFtools. Gigascience, 2021. 10(2).

45. Harris, C.R., et al., Array programming with NumPy. Nature, 2020. 585(7825): p. 357–362.

46. Virtanen, P., et al., SciPy 1.0: fundamental algorithms for scientific computing in Python. Nat Methods, 2020. 17(3): p. 261–272.

